# Evaluating human-trained virtual CD3 immunohistochemistry in feline intestinal biopsies and canine lymphoma

**DOI:** 10.64898/2026.12.08.772306

**Authors:** David Brundage

## Abstract

Paired veterinary hematoxylin and eosin (H&E) and immunohistochemistry data are scarce. We tested whether validation on human tissue can guide selection of a virtual CD3 model for feline intestinal biopsies and canine lymphoma. We trained 20 H&E-to-CD3 generators on human same-section image pairs, cross-validated them on 12 human slides by agreement in CD3-positive area, and applied them unchanged to 98 feline slides with pathologist-marked lymphocytes and 1,746 canine tiles with adjacent-section CD3. The human-selected model ranked 19th of 20 for feline lymphocyte ranking. The rank correlation between human and feline performance was *−*0.51 (97.5% confidence interval [*−*0.81, 0.03]). The selected model lost 0.142 in area under the receiver operating characteristic curve (AUROC) against the best candidate, compared with 0.058 expected from a random choice (difference 0.084, 95% confidence interval [*−*0.041, 0.113]). In dogs, the rank correlation was 0.51 (descriptive). Choosing the model on one annotated feline region reduced the median loss to 0.031. With a single pathologist’s marks on one region, the median loss was 0.024 (post hoc). A nucleus classifier trained on the same human CD3 labels ranked feline lymphocytes better than the generators (AUROC 0.85 versus 0.64–0.79). At the human threshold, the best feline generator labeled only 2.1% of nuclei positive (post hoc). Within this panel, feline annotations were a more direct guide to model selection. These annotations identify lymphocytes on H&E. Paired feline H&E and CD3 images are needed to determine whether the models localize CD3 to the correct cells.

---

Immunohistochemistry (IHC) is commonly used for the characterization of lymphocytic infiltrates, and the pan-T-cell marker CD3 is a standard stain for this purpose. An example in cats is the differentiation of low-grade intestinal T-cell lymphoma from lymphoplasmacytic enteritis. Here, no single criterion separates the two diseases reliably. Histopathology is still the mainstay of the diagnosis, and IHC and clonality testing are added where available. ^1^ In a prospective study on this differential, the distribution of CD3-positive lymphocytes and proposed, compartment-specific Ki-67 thresholds helped distinguish the two groups.^2^ A CD3 or Ki-67 stain that is not produced in the laboratory but computed from the routine H&E section, i.e., a virtual stain, could thus be of help here. This does, however, require that the virtual stain can be trusted in the species it is applied to.

Several virtual IHC methods train conditional generative models on registered pairs of H&E and IHC images. ^3–7^ Public paired datasets include human breast and intestinal tissue.^4;5;8^ Published veterinary models have been trained on canine H&E and IHC pairs.^9;10^ In cats, a recent intestinal biopsy study used IHC to assess diagnoses and released H&E tiles.^11;12^ We did not identify a public cohort of spatially matched H&E and CD3 images from feline intestinal biopsies suitable for evaluating cell-level CD3 localization. A laboratory that wants to apply a model trained on human tissue to cats or dogs will thus have to choose among several candidate models, while the validation evidence for this choice comes from another species, another laboratory and another disease. This choice carries a risk. It has been shown that models with equivalent held-out performance can behave differently under distribution shift,^13^ and that the relationship between in-distribution and out-of-distribution performance varies in strength and in direction.^14;15^ For virtual IHC, the choice is further complicated by three aspects. Firstly, there are different ways to score a virtual stain. Image similarity and spatial agreement of the stain can give different assessments of a model.^16^ Here we considered agreement in stained area and the ranking of individual cells as separate endpoints. Secondly, color normalization can be used to control variation in the target H&E images.^17–19^ The choice of preprocessing is therefore part of model selection. Lastly, a virtual stain is computed from nothing but the H&E image. A classifier that predicts the marker status directly from the H&E is thus its natural comparator. Such a comparison has been made for label-free microscopy,^20^ and for H&E-to-IHC translation in the subtyping of pancreatic cancer, where the virtual stain improved the classification.^21^ Here we compared the two approaches after transfer from human to veterinary tissue.

In the present work, we asked three questions about the use of human-trained virtual CD3 models in feline intestinal biopsies and canine lymphoma. The first question was if the human validation metric ranks the models according to their performance in cats and dogs. The second was how much can be gained if the model is instead selected on a few annotated regions of the target. The third was if the virtual stains identify lymphocytes better than nucleus classifiers that were trained on the same human CD3 images. As a second task, we additionally replicated a published method on human breast Ki-67,^5^ which is a marker that is read as an index. It should be noted that not only the species differs between the human source and the two targets, but also the laboratory, the disease and the reference standard. We thus do not attribute any effect to the species alone.

## Materials and Methods

### Data

The 20 H&E-to-CD3 generators were validated on held-out human slides and then applied without retraining to two veterinary datasets (Figure 1). Four public datasets were used in this study (Table 1). For training, we used same-section H&E and CD3 image pairs from a Crohn’s disease biopsy cohort that included pediatric and adult patients. ^8;22^ The source collection was scanned at 40*×* (0.22 µm/pixel). We used 642 pairs of 512-pixel tiles from 12 slide IDs at a nominal 0.88 µm/px. The unit of analysis was the slide. For summaries on tile level, only the 600 tiles with at least 20% tissue were considered.

**Figure 1:**
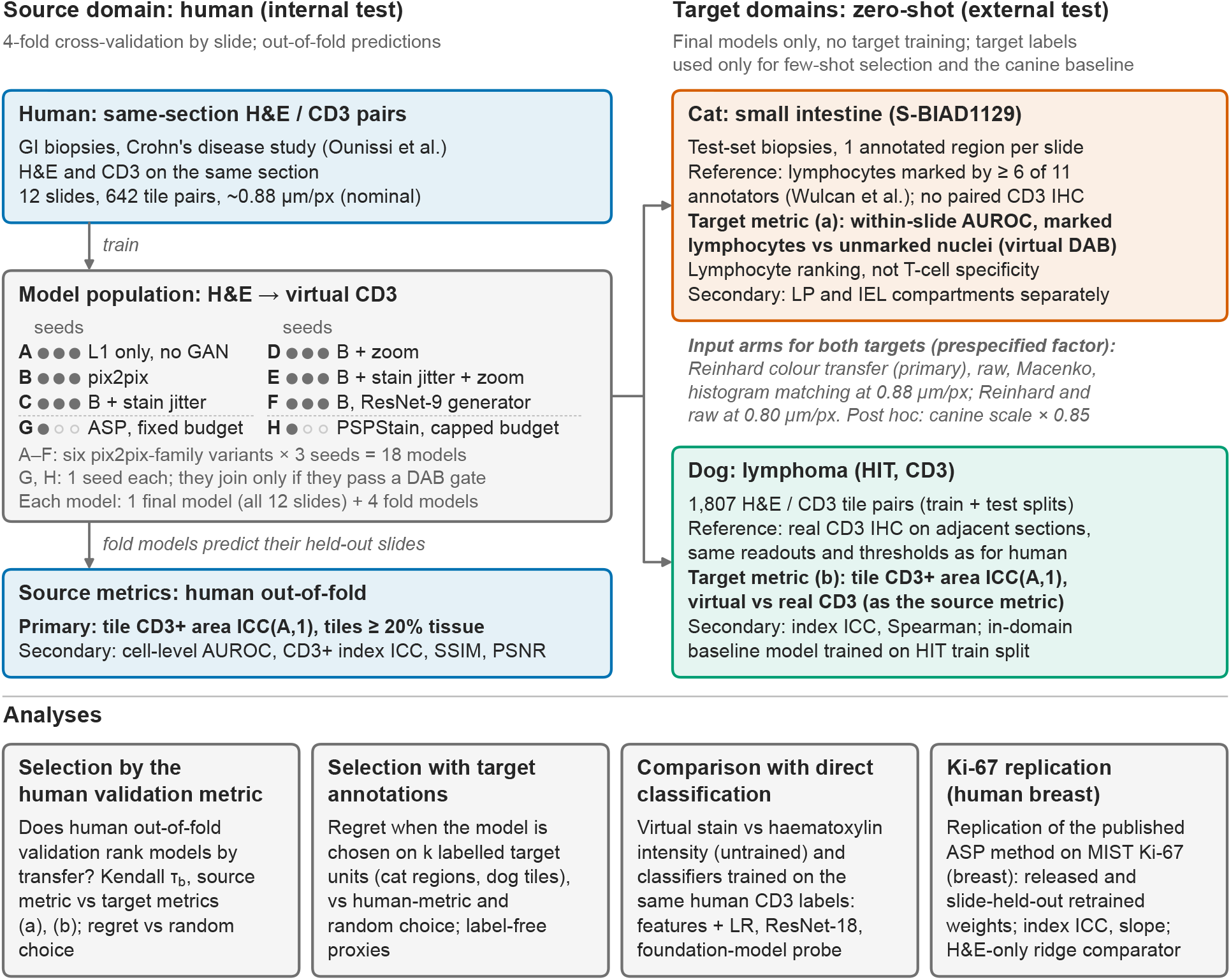
Study design. Left: H&E-to-CD3 generators (recipes A–H) were trained on human same-section H&E and CD3 pairs and validated by cross-validation on held-out slides. Right: the final models were applied without retraining to feline small-intestinal biopsies, where the reference is lymphocytes marked by pathologists on H&E, and to canine lymphoma, where the reference is CD3 on adjacent sections. Bottom: the four analyses. ICC, intraclass correlation coefficient; AUROC, area under the receiver operating characteristic curve; DAB, 3,3*^′^*-diaminobenzidine; GI, gastrointestinal; LP, lamina propria; IEL, intraepithelial lymphocytes; LR, logistic regression.

**Table 1:**
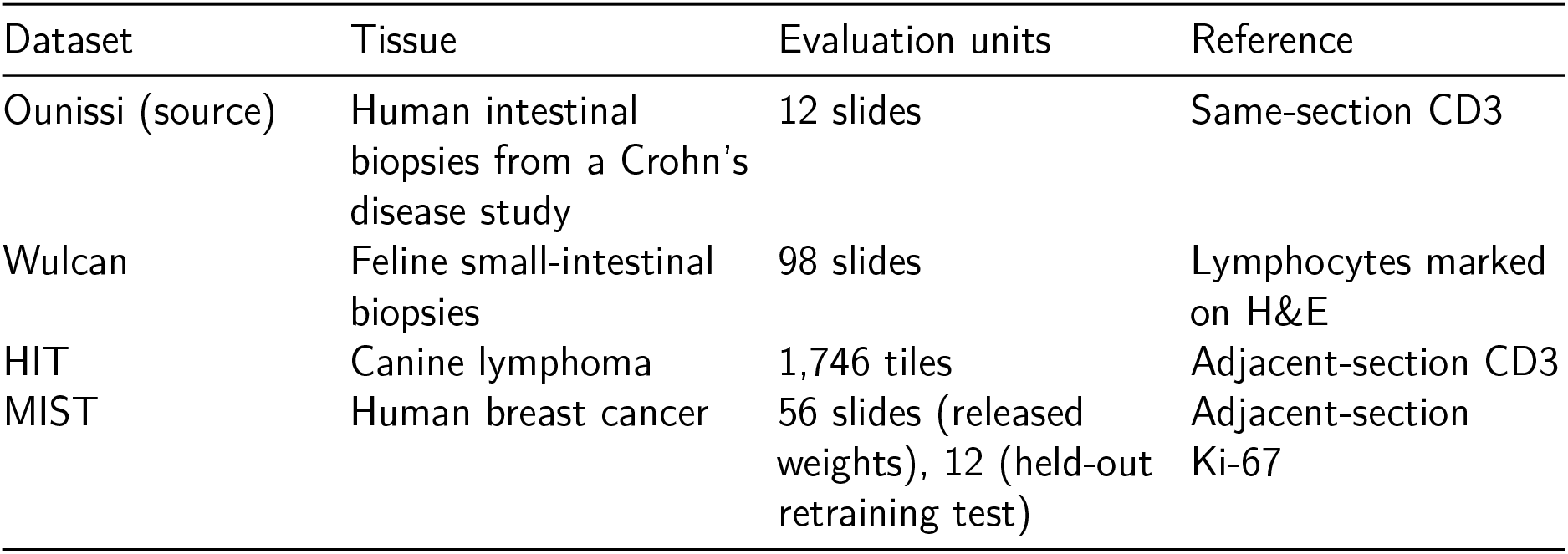
Datasets and reference standards. The canine counts are tiles, and the feline reference is lymphocyte identity on H&E. Full dataset descriptions and inclusion counts appear in Supplemental Table S20. H&E, hematoxylin and eosin.

As the feline target, we used the test set of Wulcan et al.^23^ (BioImage Archive S-BIAD1129).^24^ The source study sampled one small-intestinal biopsy slide per case. On each test slide, 11 veterinary anatomic pathologists marked the intraepithelial and lamina propria lymphocytes on H&E within one region of about 5,000 µm^2^. The public feline dataset contains no paired CD3 images, so the reference is lymphocyte identity, not CD3 status. We assumed that the 11 annotation owners who marked every region are these pathologists. Of the 105 slides with an annotated region, 104 could be analyzed (Supplemental Table S20). The primary endpoint further required at least 5 nuclei of each class, which was the case for 98 slides.

As the canine target, we used the HIT dataset of canine lymphoma^9^ (1,807 H&E and CD3 tile pairs, 1,746 after a tissue filter). The authors confirmed that paired images came from adjacent sections (author response, item 6). We therefore assessed agreement per tile because individual nuclei could not be matched reliably. Further, HIT does not provide animal identifiers. The canine intervals therefore resample tiles, which understates the variance, and we regard all canine results as descriptive. The pixel size of HIT is also not stated, so we estimated it from nucleus diameters before any model was applied.

The Ki-67 replication was carried out on MIST,^5^ where H&E is paired with adjacent-section Ki-67 IHC of human breast cancer. The released validation tiles come from slides that also contributed training tiles. The authors list 1,000 Ki-67 test tile pairs. We evaluated the released ASP weights on 999 of these pairs from 56 slides and additionally retrained ASP with 12 slides held out.

### Models and training

We used six training recipes derived from pix2pix^3^ (A–F; Table 2), and each recipe was trained three times with different random seeds. Our pix2pix baseline (recipe B) used a U-Net generator,^25^ a PatchGAN discriminator, and least-squares adversarial and L1 losses. ^26^ In each of the other recipes, one factor was changed: In recipe A the adversarial loss was removed, in recipe C stain jitter was added to the input,^19^ in recipe D zoom augmentation was added, in recipe E both augmentations were used, and in recipe F the U-Net was replaced by a residual generator adapted from Johnson et al.^27^ Additionally, two published methods, ASP^5^ and PSPStain,^6^ were each trained once with the code provided by the authors. For PSPStain, 57% of the published training budget was used. Together, these 20 generators form the candidate panel. In the following, a single trained model is referred to by its recipe letter and its run number (e.g., F2), and ASP and PSPStain are denoted G1 and H1 in figures and tables.

**Table 2:**
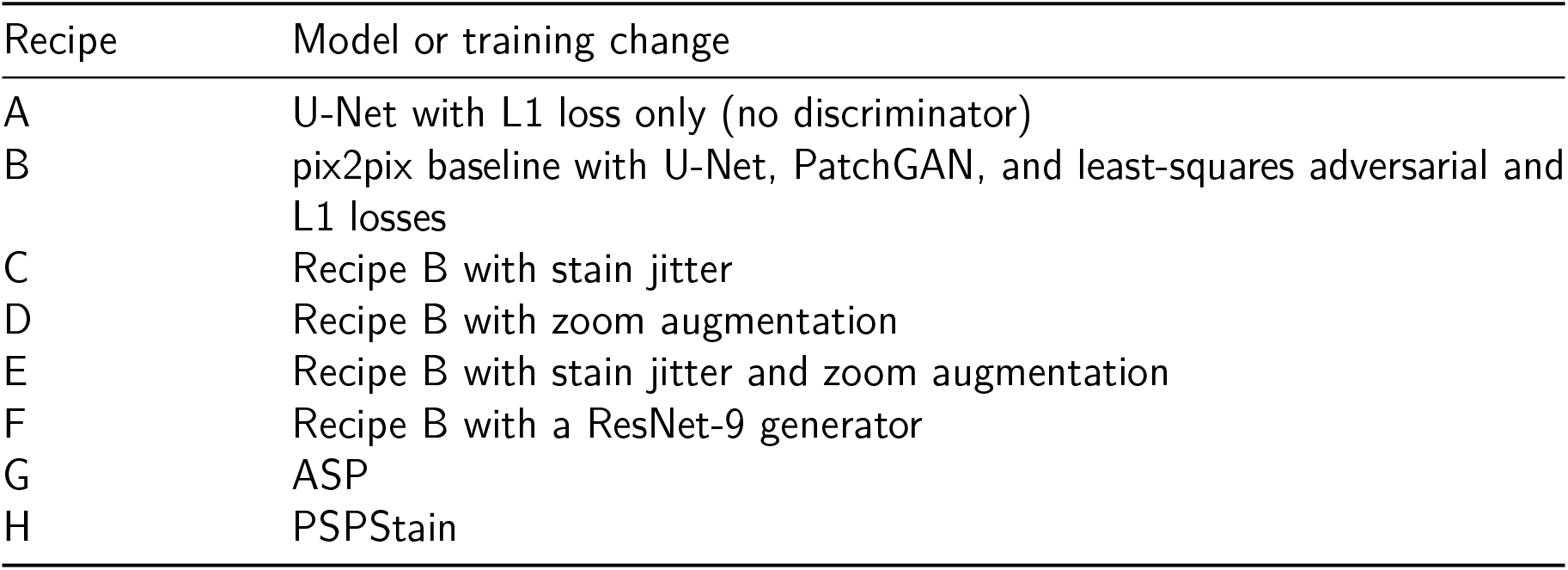
Generators trained on human same-section H&E and CD3 image pairs. Recipes A–F each had 3 training runs. G and H each had one. This gave 20 candidates. Two earlier pilot models were excluded from the primary analyses. Training budgets and pilot details appear in Supplemental Table S21. H&E, hematoxylin and eosin.

Each generator was validated in a 4-fold cross-validation by slide. The final model, which was trained on all 12 slides, was then applied to the feline and canine images. The human-trained panel and its direct comparators used no veterinary labels for training, tuning or threshold setting. Target annotations were used in the model-selection experiment. A separate canine baseline was trained on the HIT training split (Supplemental Section S15). Training details and the status of each planned generator are given in Supplemental Section S1 and Supplemental Table S1.

### Input preprocessing

In a preliminary experiment with two pix2pix models, we observed that almost no virtual stain was produced when feline H&E was presented as scanned. We therefore color-matched the target H&E to the human training images with Reinhard-style color transfer ^17^ at 0.88 µm/px, and this was used as the primary input for both targets. To assess how much the results depend on this choice, every model was additionally applied under five other preprocessing conditions (input arms). These were unnormalized input, Macenko normalization^18^ and histogram matching at the same resolution, as well as unnormalized and Reinhard input at 0.80 µm/px.

### Readouts and endpoints

The stain was quantified by color deconvolution.^28^ A single threshold on the optical density of 3,3*^′^*-diaminobenzidine (DAB) was used for the real and virtual images of all species without any adaptation. This threshold was determined on the real human CD3 images by Otsu’s method (0.0669).^29^ We define the *CD3+ area* of a tile as the DAB-positive fraction of its tissue, and the DAB score of a nucleus as the mean DAB within a disc of 2.64 µm around it. StarDist detected the feline H&E nuclei.^30^ Human lymphocyte-like nuclei were identified by thresholding and shape filtering of the hematoxylin channel. On IHC, cells for the index and density readouts were detected with a difference-of-Gaussians filter (Supplemental Section S1).

For model selection, the agreement between the virtual and the real CD3+ area was calculated across the tiles of the held-out human slides with the intraclass correlation coefficient ICC(A,1).^31^ We fixed this ICC in advance as the human validation metric. Additionally, the ICC of the CD3+ cell index, the structural similarity index (SSIM)^32^ and a cell-level AUROC of the virtual DAB for the real CD3 status among lymphocyte-like nuclei were calculated on the human slides as secondary human metrics. A post hoc comparison of alternative CD3+ index readouts is given in Supplemental Table S8.

On the feline slides, we calculated for each model the within-slide AUROC of its DAB score for marked lymphocytes against unmarked nuclei (feline endpoint). The AUROCs of the slides were pooled with weights proportional to their number of positive–negative pairs. This endpoint describes the ranking of lymphocytes and not T-cell specificity. Because continuous DAB values are used, a high AUROC is also possible for a model that produces only little visible stain. On the canine tiles, we calculated the tile-level ICC(A,1) between the virtual and the real CD3+ area (canine endpoint). For Ki-67, the endpoint was the percentage of positive nuclei among all detected nuclei, which differs from the clinical breast Ki-67 index scored among invasive tumour cells.^33^

#### Feline reference labels

The marks of the 11 pathologists were clustered, and a nucleus was counted as a *consensus lymphocyte* if a cluster with marks from at least 6 pathologists was located within 3 µm of it. Nuclei without any cluster of marks within 3 µm were counted as *unmarked*, and all remaining nuclei were excluded. After the results were known, we noticed that neighbouring marks in dense infiltrates are merged by the clustering, so that some nuclei next to individual marks had been counted as unmarked. As a post hoc sensitivity analysis, we therefore repeated the feline analyses with a second reference, in which the marks of each pathologist are matched one-to-one to nuclei (Supplemental Section S11).

### Comparators

As comparators, we trained nucleus classifiers on the CD3 status of the individual nuclei, which was derived from the same human CD3 images. With these classifiers, it can be tested if the generation of an image has any benefit over a direct prediction of the marker. The primary comparator was a ResNet-18^34^ pretrained on ImageNet^35^ (torchvision IMAGENET1K_V1 weights). It was trained three times on patches of 56 µm centered on the nuclei. For each nucleus, the predicted probabilities of the three runs were averaged, and all results of this classifier were calculated from the averaged score. Further, we used the hematoxylin intensity in the nuclear disc (no training), a logistic regression on ten hand-crafted nuclear features and a linear probe on a pathology foundation model^36^ as secondary comparators. As the classifiers learn the cell-level readout directly, they are favoured on cell-level endpoints. All classifiers were evaluated on the held-out human slides and applied unchanged to the same feline nuclei as the virtual stains. For the canine tiles, only the rank correlation with the real CD3+ area was compared.

### Statistical analysis

Kendall’s *τ_b_* ^37;38^ between the human validation metric and the target endpoint was calculated across the 20 generators, separately for cats and dogs. This was the primary analysis. Confidence intervals were obtained with a two-level percentile bootstrap with 2,000 replicates. In each replicate, the models were resampled, and the human slides, the feline slides and the canine tiles were resampled as well. Because there are two targets, we report 97.5% intervals (Bonferroni adjustment).

We also calculated the *selection regret*. For this, the target endpoint of the model with the best human validation metric was subtracted from the target endpoint of the best model. The expected regret of a random choice is the target endpoint of the best model minus the mean of all models, and both values were compared. We did not define a threshold for an adequate model, so the regret only measures the distance to the best candidate of this panel.

The three runs of a recipe share all design choices. For this reason, we added two post hoc analyses in which the 8 configurations (recipes A–F, ASP and PSPStain) are the units. The first one is a hierarchical bootstrap, in which the configurations were resampled first and the runs second. In the second one, *τ_b_* was calculated over the configuration means and tested with an exact permutation test.

For the selection with target annotations, we drew *k* feline regions (one per slide) or *k* canine tiles at random. The model with the best endpoint on the drawn units was selected, and its regret was calculated on the units that had not been drawn. This was repeated 1,000 times. For the comparison with direct classification, the per-slide difference in feline AUROC between a generator and the ResNet-18 classifier had been prespecified as the contrast, for the human-selected generator and for the generator with the median feline AUROC. We report its median with a slide-bootstrap interval for both. In the Ki-67 replication, the agreement between the virtual and the real index was calculated per tile and per slide, and a ridge regression on H&E features was used for comparison. The contributions of preprocessing, recipe and training run to the target performance were described by a partition of the sums of squares. For intervals over human slides, a leave-one-slide-out jackknife was used, and intervals over feline slides are based on a slide bootstrap. The sensitivity analyses are defined in Supplemental Section S4.

The analysis plan was fixed before the candidate panel was trained, but it was not registered externally. The Ki-67 replication and two pilot models had been run before the plan was written, so their results were known at that time. The plan also contained categorical rules for reading the primary result. Their outcome is given in Supplemental Section S9, and in the main text we interpret the estimates and the intervals directly. Analyses that were added after the results were known are marked as post hoc. They were not adjusted for multiplicity, and none of them replaces a planned analysis (Supplemental Section S5).

### Ethics

This study recruited no human participants, used no live animals and collected no tissue. It is a secondary analysis of previously published, publicly released images and annotations, ^5;9;22;24^ and no attempt was made to identify any patient, animal or owner. Sex was not analyzed as a factor.

### Use of AI tools

Generative AI tools (Claude Fable 5.1) were used to assist with drafting and editing this manuscript and with developing the software used to run the experiments. ChatGPT assisted with journal formatting and editorial revisions. The author reviewed and revised all AI-assisted material and takes full responsibility for the content, analyses and conclusions.

### Data availability

The source images and annotations are publicly available. Human source data: same-section H&E and CD3 pairs from a Crohn’s disease biopsy cohort,^8^ Zenodo record 16751426, version 1 (https://zenodo.org/records/16751426), CC BY 4.0.^22^ Feline target data: small-intestinal biopsy whole-slide images and pathologists’ lymphocyte annotations,^23^ BioImage Archive S-BIAD1129 (https://doi.org/10.6019/S-BIAD1129), CC BY 4.0.^24^ Canine target data: paired canine lymphoma H&E and CD3 tiles from HIT,^9^ Hugging Face repository wzhang472/HIT (https://huggingface.co/datasets/wzhang472/HIT); its dataset card is tagged CC BY 4.0, and the authors’ dataset license file excludes commercial use. Ki-67 replication: the MIST Ki-67 subset and the released ASP weights, ^5^ both linked from the authors’ repository (https://github.com/lifangda01/AdaptiveSupervisedPatchNCE), where we found no separate license for the data or weights. Third-party code and models included PSPStain,^6^ ASP,^5^ and the Midnight-12k foundation model^36^ (kaiko-ai/midnight, MIT license).

The study code for training, inference and analysis is maintained in a GitHub repository (https://github.com/Brundage-VAIL/virtual-ihc-cross-species). The README describes how to reproduce the analyses. The study-trained checkpoints and derived label and result tables are held locally.

## Results

### Performance on human, feline and canine tissue

On the held-out human slides, the 20 generators reached a median ICC of 0.80 for the agreement between virtual and real CD3+ area (range 0.68 to 0.86; Supplemental Table S3). The highest human score was achieved by a model with a ResNet generator, F2 (0.86; 95% CI [0.72, 0.93]), which was only slightly ahead of PSPStain (0.85).

On the color-matched feline input, the generators ranked marked lymphocytes above unmarked nuclei with a median AUROC of 0.76 (range 0.64 to 0.79). For comparison, the hematoxylin intensity alone reached an AUROC of 0.68, which was exceeded by 16 of the 20 models. On canine lymphoma, the median ICC for the agreement between virtual and real CD3+ area was 0.21 (range 0.06 to 0.40). Results by recipe are shown in Supplemental Figure S1 and Supplemental Table S2.

We also observed that the performance on cats varied between training runs of the same recipe. In a pilot experiment with two recipes, the models that were trained in the cross-validation folds of one recipe differed by up to 0.144 in AUROC. This is more than the average difference between the two recipes (0.045; Supplemental Figure S2).

### Selection by the human validation metric

On cats, the model that was selected by the human validation metric, F2, ranked 19th of 20 in feline lymphocyte ranking (Figure 2, Table 3). The best candidate was A2, a model trained without an adversarial loss. Compared to this model, the regret of the selected model was 0.142 AUROC (95% CI [0.018, 0.171]), while the expected regret of a random choice was 0.058 ([0.035, 0.082]). The difference between both was 0.084 (95% CI [*−*0.041, 0.113]). The regret of the selected model could thus not be distinguished from the regret of a random choice. For Kendall’s *τ_b_* between the human metric and the feline AUROC, we found a value of *−*0.51 (97.5% CI [*−*0.81, 0.03]). The estimate was negative, and the interval included 0 but excluded a moderately positive relation. The prespecified interpretation rule and its outcome are given in Supplemental Table S5.

**Figure 2:**
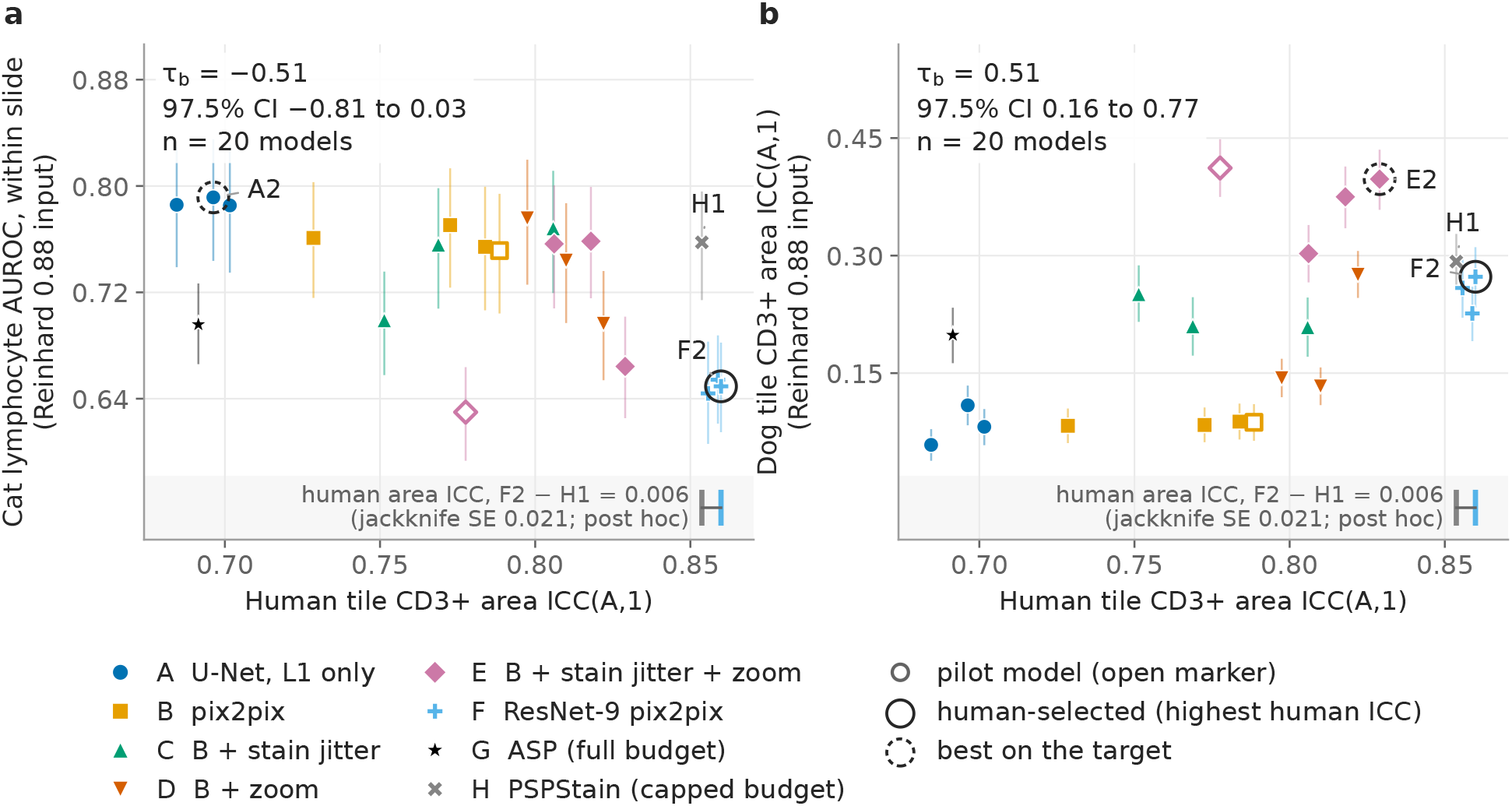
Human validation against performance on the targets for the 20 generators, on color-matched input. x-axis: cross-validated human tile CD3+ area ICC. (a) Cats: within-slide AUROC for marked lymphocytes against unmarked nuclei. (b) Dogs: tile CD3+ area ICC against adjacent-section CD3. Solid ring: the model selected by the human metric; dashed ring: the best model on the target. Labels give the recipe letter (Table 2) and the training run. Bars are 95% CIs of the target metric (dogs: tile bootstrap, descriptive). The gray band shows the human scores of the two leading models and their difference. Open markers are pilot models, which are not part of *τ_b_*.

**Table 3:** Selection by human validation in the panel of 20 generators, on color-matched input. The feline endpoint was within-slide lymphocyte AUROC. The canine endpoint was tile-level CD3-positive area ICC (descriptive). Brackets give two-level bootstrap confidence intervals (97.5% for rank correlation and 95% for regret). Rank is post hoc. Full estimates and sensitivity analyses appear in Supplemental Table S22. AUROC, area under the receiver operating characteristic curve; ICC, intraclass correlation coefficient.

| Estimate | Cats (98 slides) | Dogs (1,746 tiles) |
|---|---|---|
| Kendall *τ<sub>b</sub>* | −0.51 [−0.81, 0.03] | 0.51 [0.16, 0.77] |
| Rank of human-selected model (1 = best) | 19 of 20 | 6 of 20 |
| Regret of human-selected model | 0.142 [0.018, 0.171] | 0.125 [0.000, 0.199] |
| Expected regret of random choice | 0.058 [0.035, 0.082] | 0.195 [0.097, 0.232] |
| Regret difference (human-selected minus random) | 0.084 [−0.041, 0.113] | −0.071 [−0.123, 0.026] |

It has to be considered that this result is based on only few independent units. The three runs of recipe F had the highest human scores and at the same time the lowest feline AUROCs. Further, the lead of the selected model over PSPStain on the human metric was only 0.006 (jackknife SE 0.021), although PSPStain ranked the feline lymphocytes better (AUROC 0.76 compared to 0.65). When we resampled the human slides, the metric chose a model of recipe F in a fraction of 0.63 of the resamples and PSPStain in 0.30 (post hoc; Supplemental Figure S3). We then repeated the analysis with the 8 configurations as units (post hoc). For *τ_b_* the hierarchical bootstrap gave a 95% interval of [*−*0.79, 0.19], and over the configuration means *τ_b_* was *−*0.36 (exact *p* = 0.28). Among the 18 models of recipes A–F, which had been prespecified as a sensitivity analysis, *τ_b_* was *−*0.66 (97.5% CI [*−*0.86, *−*0.10]; Supplemental Table S6). With the human cell-level AUROC as validation metric in place of the area ICC, *τ_b_* was *−*0.09 (95% CI [*−*0.47, 0.36]), and on unnormalized feline input it was *−*0.09 (97.5% CI [*−*0.47, 0.38]), i.e., the estimate was specific to the metric and to the input. Results across endpoints are shown in Supplemental Figure S4 and Supplemental Table S7. The position of the selected model did, however, not depend on how the slides were weighted. When every slide contributed equally instead of by its number of nucleus pairs (post hoc), the selected model ranked 20th by the mean and 19th by the median of the per-slide AUROCs (*τ_b_ −*0.57 for the mean).

The second feline reference (post hoc) changed the level of the AUROC, but not the selection result. Of the 2,646 nuclei that were unmarked under the planned reference, 247 became consensus lymphocytes and 162 were no longer scored. The median AUROC of the generators was 0.869 instead of 0.756. Here, we found a *τ_b_* of *−*0.54 (97.5% CI [*−*0.83, 0.02]), and the ranking of the models was almost unchanged (Supplemental Table S9, Supplemental Table S10). Supplemental Figure S5 shows how the AUROC changed with the definition of an unmarked nucleus.

As Figure 3 illustrates, the human area ICC and the feline AUROC did not reward the same behavior. On the human tiles, the models that painted more DAB also had the higher area ICC (*τ_b_* 0.737 across the models; post hoc). The feline AUROC, however, is calculated from continuous DAB values. The best model on cats reached an AUROC of 0.79, although only a fraction of 0.021 of the nuclei were positive at the threshold (post hoc). The human-selected model painted discrete deposits (fraction 0.051), but ranked the lymphocytes less well (Supplemental Table S17).

**Figure 3:**
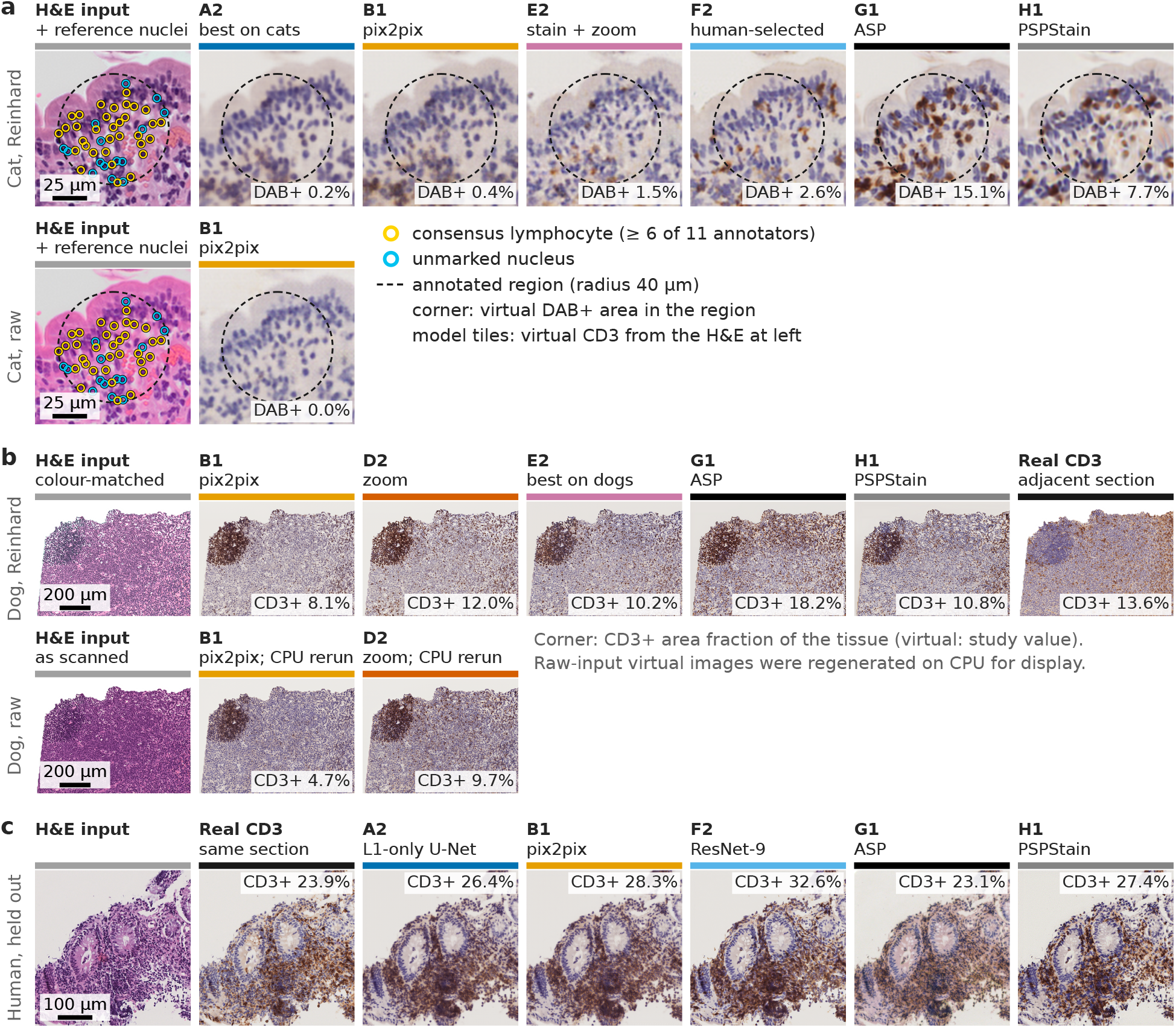
Examples of model-generated virtual CD3 images, chosen by fixed rules that do not use model performance on the targets (Supplemental Section S6). (a) Cat small intestine with color-matched (top) and unnormalized (bottom) input; yellow rings mark consensus lymphocytes, cyan rings unmarked nuclei, and the dashed circle the annotated region. (b) Canine lymphoma; the real CD3 is on an adjacent section. (c) Human biopsy from a held-out slide. Corner values give the DAB-positive area. Labels give the recipe letter and training run (Table 2). Single examples are not evidence of accuracy.

On dogs, *τ_b_* was 0.51 (97.5% CI [0.16, 0.77]). Here, the selected model ranked 6th, and its regret was 0.125, compared to 0.195 for a random choice. The canine estimate was dependent on the input (*τ_b_* 0.16 on unnormalized input). It was also close to 0 once we took the hematoxylin-positive area of each tile into account (partial *τ_b_ −*0.042; post hoc), which suggests that it reflects how much DAB a model paints. Between the feline and the canine performance, the point estimate of *τ_b_* was negative (*−*0.41; 95% CI [*−*0.69, *−*0.14]). Supplemental Figure S6 shows how the canine ICC varied with the assumed pixel size.

### Input preprocessing

The preprocessing had a larger influence on the target performance than the recipe (Figure 4). Considering the 18 models of recipes A–F and the six preprocessing conditions, 61% of the variation in feline AUROC and 66% of the variation in canine ICC were attributable to the preprocessing, while the recipe accounted for 11% and 18%, respectively. The direction of the effect was, however, not the same for both species. With unnormalized feline H&E, there were almost no virtual CD3-positive nuclei (median fraction 0.002, compared to 0.028 after color matching). The median AUROC was 0.65 in this case, and 1 of the 20 models exceeded the hematoxylin intensity alone, compared to 16 after color matching. In contrast, the unnormalized canine input led to the highest canine agreement (median ICC 0.37, compared to 0.21 after color matching). On both targets, the best model was also not the same when the preprocessing was changed (Supplemental Table S11). Recipe contrasts within each preprocessing condition are given in Supplemental Table S12.

**Figure 4:**
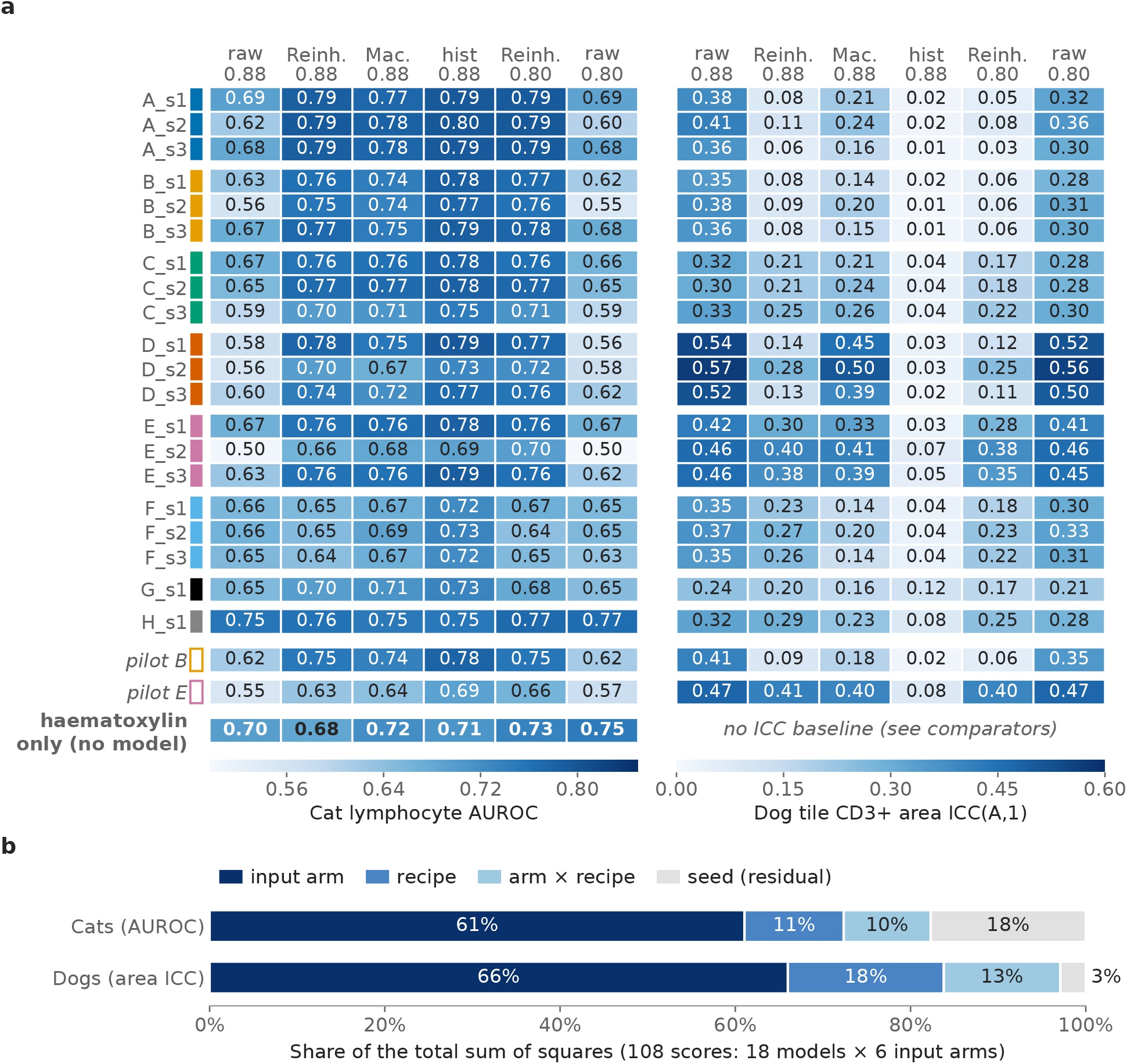
Effect of input preprocessing. (a) Target performance of every model (rows) under six preprocessing conditions (columns: unnormalized, Reinhard, Macenko or histogram matching, at 0.88 or 0.80 µm per pixel); the bottom row of the feline panel is hematoxylin intensity alone. (b) Share of the variation in target performance attributable to preprocessing (input arm), recipe, their interaction and the training run, over the 18 models of recipes A–F.

### Selection with target annotations

When the model was selected on a few annotated feline regions, the regret was lower than with the selection by the human metric (Figure 5, Supplemental Table S13). The median regret was 0.031 with one annotated region, 0.017 with three regions and 0.000 with 20 regions. On the same held-out slides, the median regret of the human-selected model was 0.142, and the expected regret of a random choice (the mean over all candidates) had a median of 0.058. A single region was, however, not always reliable, as the 90th percentile of its regret was 0.104. We additionally performed a paired comparison (post hoc), in which the regret of the human-selected model was subtracted from the regret of the choice made on one region. This difference was *−*0.104 (95% CI [*−*0.137, *−*0.075]), and *−*0.066 (95% CI [*−*0.129, 0.016]; Supplemental Figure S7, Supplemental Table S14) when the uncertainty of the human selection was included.

**Figure 5:**
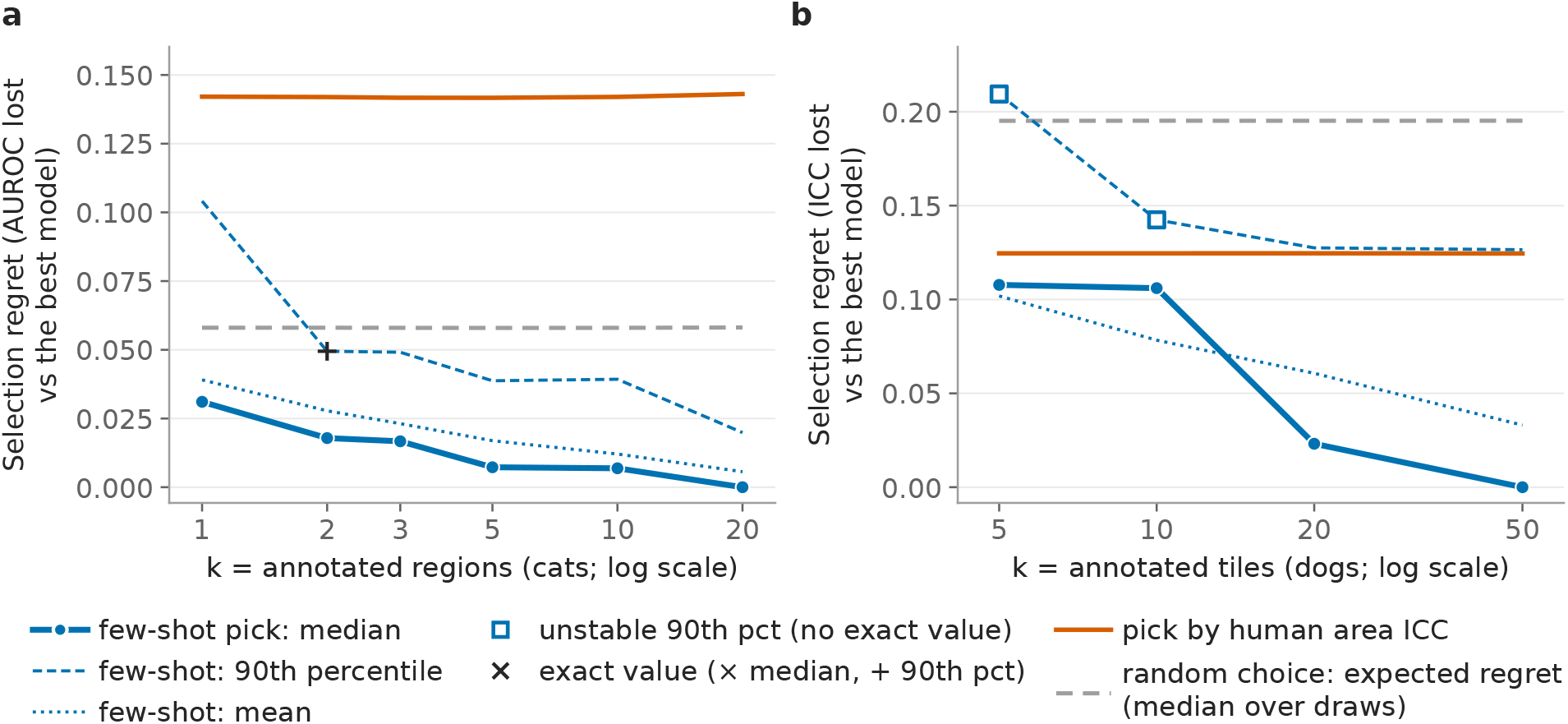
Selecting a model on *k* annotated target units. Regret is the endpoint of the best model minus that of the chosen model on the held-out remainder (1,000 draws per *k*). (a) Cats: *k* annotated regions, one per slide. (b) Dogs: *k* tiles; open squares mark 90th percentiles that are imprecise. Orange line: selection by the human validation metric (median over the draws). Gray dashed line: expected regret of a random choice, which is the mean regret over all candidates on a held-out remainder, shown as its median over the draws. It is not the regret of one randomly drawn model, whose tail probability is given in the text.

It should be kept in mind that each feline region carries the marks of 11 pathologists, so that one region represents more annotation effort than the pass of a single pathologist. We therefore repeated the selection with the marks of one pathologist on one region and scored the chosen model against the consensus reference on the remaining slides (post hoc; 1,025 combinations of reader and slide; Supplemental Section S3). The median regret was 0.024 (95% CI [0.021, 0.031], resampling the selection slides only) and the 90th percentile was 0.096. Between the 11 readers, the 90th percentile ranged from 0.045 to 0.134. For the consensus on one region, the corresponding values over all slides were 0.030 and 0.099. The observed regrets were thus similar. The two selections do, however, not use the same rule for assigning marks to nuclei, and they were scored on overlapping slides, so that neither an equivalence nor an advantage of the single reader can be concluded. The single reader and the consensus chose the same model on a slide in only 31% of the cases. A regret above 0.10 occurred in 7% of the single-reader choices and in 10% of the consensus choices, compared to 20% when one candidate was drawn at random. Also, the procedure only finds the best of the evaluated candidates, which does not mean that the chosen generator is adequate, and the marks identify lymphocytes on H&E and not the expression of CD3.

### Comparison with direct classification

The ResNet-18 nucleus classifier performed better than the generators in ranking feline lymphocytes (Figure 6). Its AUROC on the feline slides was 0.85 (95% CI [0.80, 0.88]), while the generators reached values between 0.64 and 0.79. For the two prespecified comparisons, we calculated the per-slide difference in AUROC between a generator and the classifier (generator minus classifier; 98 slides). Its median was *−*0.214 (95% CI [*−*0.253, *−*0.194]) for the human-selected generator and *−*0.074 (95% CI [*−*0.106, *−*0.049]) for the generator with the median feline AUROC (C1). Considering all generators post hoc, the point estimate was below the classifier in every case. This also applied to the best model on cats (*−*0.041; 95% CI [*−*0.068, *−*0.015]). With the second feline reference, the difference to the human-selected generator was unchanged (*−*0.222; 95% CI [*−*0.261, *−*0.192]), whereas the best generator came closer to the classifier (*−*0.018; 95% CI [*−*0.035, *−*0.005]). The classifier was also ahead of the human-selected generator on the held-out human slides, where its cell-level AUROC was 0.84 (median per-slide difference *−*0.071; 95% CI [*−*0.109, *−*0.054]). The feline analysis restricted to intraepithelial lymphocytes against unmarked nuclei is given in Supplemental Table S18.

**Figure 6:**
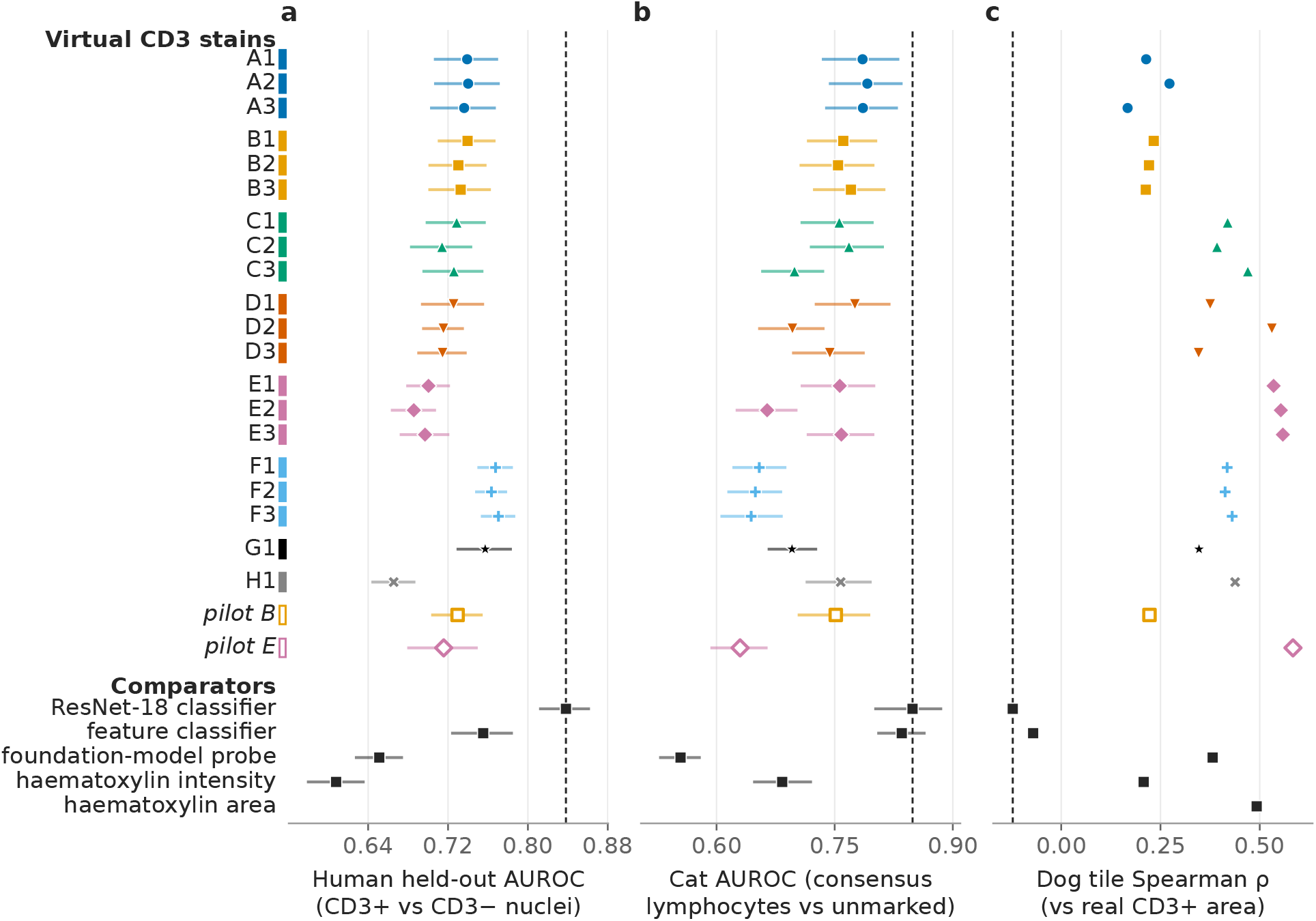
Virtual stains against direct classifiers trained on per-nucleus labels from the same human CD3 images. (a) Human held-out slides: cell-level AUROC for real CD3 status. (b) Cats: AUROC for marked lymphocytes against unmarked nuclei, color-matched input. (c) Dogs: Spearman correlation with real CD3+ area per tile (descriptive; no intervals). Dashed line: the ResNet-18 classifier. Bars are 95% CIs. Labels give the recipe letter and training run (Table 2).

We further wanted to know if the virtual stain contains information that the classifier does not have. For this, both scores were combined in a logistic model, which was fitted on human nuclei (post hoc). The feline AUROC of the classifier changed by *−*0.0033 to 0.0018 through the combination, depending on the generator, and all 95% intervals included 0 (Supplemental Section S17).

For dogs, the outcome was dependent on the preprocessing. With color-matched input, none of the comparators ranked the tiles better than the hematoxylin-positive area of the tile did (Spearman correlation with real CD3+ area 0.49; classifier *−*0.12). With unnormalized input, the classifier was equal to or better than the hematoxylin-positive area (0.47 compared to 0.45; Supplemental Table S16).

### Ki-67 replication

For Ki-67, ASP was evaluated in two ways. First, we applied the weights released by the authors to the 999 validation tiles analyzed from 56 slides. Averaged over the slide indices, the index was 8.6% for the virtual stain and 19.2% for the real stain. The virtual index was thus compressed, and the slope of the virtual on the real index was 0.08 ([*−*0.03, 0.20]). Accordingly, the slide-level ICC between both was only 0.09 ([*−*0.04, 0.23]; Supplemental Figure S8). It has to be added that these slides had also contributed training tiles, so that this estimate is optimistic. Second, we retrained ASP with 12 slides held out, which resulted in a slide-level ICC of 0.12. In both evaluations, the agreement could not be distinguished from the agreement of a ridge regression on H&E features (Supplemental Table S19). We also looked at the SSIM, which was only weakly related to the error of the index (Spearman *−*0.20 with the released weights).

## Discussion

In the panel of 20 human-trained generators investigated in the present study, the one with the highest validation score on human tissue turned out to be among the poorest in terms of lymphocyte ranking in feline biopsies and, in addition, the regret associated with it was not distinguishable from the regret of a model chosen at random. This position of the selected model was the same when the slides were weighted equally and when the second feline reference was used, and we consider it the more robust part of the finding. However, it has to be noted that a negative relationship between the performance on human and on feline tissue has not been demonstrated here, as zero was included in the primary interval and the interval became wider in the analyses in which the training runs belonging to the same recipe were no longer considered to be independent of each other. On the other hand a moderately positive relationship could be excluded, which is of importance because model selection based on human validation data relies on such a relationship. Although the use of held-out source data is one approach to model selection in domain generalisation,^39^ it has been described previously that models performing equally on the source data may diverge under shift^13^ and also that the relationship between in-distribution and out-of-distribution performance may be positive as well as negative.^14;15^ In this panel both the tissue source and the endpoint changed between human and feline evaluation. There are two observations which help to explain this result. The first one is that the amount of stain was rewarded by the human metric, since the agreement in CD3+ area was higher the more DAB was painted by a model, while for the ranking of lymphocytes in a different species it is rather the localization of the stain in relation to the single nuclei that is of relevance. The second one is the fragility of the selection, which was dependent on one single recipe the runs of which performed best on human tissue and worst on cats, on a margin between the two leading models which was too small to be resolved with 12 human slides, and furthermore on single training runs, the feline performance of which differed more than the recipes did on average.

The results also show that the preprocessing was a part of the model. Color matching to the human training stain was needed before the generators produced any stain on feline H&E. On canine tissue, however, the same color matching reduced the agreement, and the best model was a different one when the preprocessing was changed. Stain normalization is one approach to controlling color variation in computational pathology.^19;40^ In our experiments, a validation result described a model in combination with its preprocessing.

The comparison with direct classification is relevant to the question whether image generation is the right tool for this task. A nucleus classifier that was trained on the same human CD3 images ranked the feline lymphocytes better than the human-selected generator and, considering the point estimates, also better than every other generator. Its lead over the human-selected generator did not depend on the feline reference, whereas the best generator came close to the classifier with the second reference. Moreover, the AUROC of the classifier changed by a few thousandths at most when the virtual stain was added to it. For lymphocyte ranking, the evaluated virtual stains thus showed no advantage over the direct prediction. A restriction of this comparison is that the classifiers were trained on the cell-level readout, while the generators were not. A cross-species precedent transferred a human-trained lymphocyte classifier with IHC-derived labels to mouse tissue.^41^ In the Ki-67 replication, the virtual index varied only little between slides although their real index differed. For the same U-Net configuration, Ji et al. reported a lower correlation between generated and measured Ki-67 labeling indices with cross-case validation than with within-slide validation (Pearson *r* = 0.66 and 0.98, respectively).^42^ Criteria that were proposed for the feline differential use thresholds on the Ki-67 index.^2^ For such thresholds, the agreement of the index and not the similarity of the images is the relevant property.

For a validation in the target species, our results point to four requirements. The first one is that evidence from the target species enters the selection step. In our experiments, one annotated region was a more direct guide than the human metric, although an imprecise one, and in a post hoc analysis the marks of a single pathologist on one region led to similar regrets. We do not conclude from this that one reader is as good as a consensus, as the two selections differed in how marks were assigned to nuclei and were not compared on independent slides. Selection also depended on the validation metric. The human SSIM (post hoc) and the agreement among the generators on unlabelled feline images (prespecified) each identified candidates with a low regret for feline lymphocyte ranking in this panel (0.004 on average over resampled human slides, and 0.006; Supplemental Table S4 and Supplemental Table S15). On dogs, however, the choice by SSIM had a higher regret than a random choice (0.321 against 0.195), so a metric that worked for cats cannot be assumed to work for another target. Whether those candidates localize CD3 to the correct cells requires paired feline H&E and CD3 measurements. The other three requirements are replicated training runs, a preprocessing that is evaluated as a part of each candidate, and a direct classifier as the comparator. None of these requirements addresses marker specificity, however. For this, paired feline H&E and IHC are required.

The reason is that the two questions need different data. Lymphocytes marked on H&E, using existing annotations from one reader on one region, were sufficient to choose among candidates according to how well they recognise lymphocyte morphology. Such marks cannot show which of these cells express CD3, however, not even when 11 pathologists mark the same region. The best generator on cats illustrates this. It ranked the marked lymphocytes with an AUROC of 0.79, while only a fraction of 0.021 of the nuclei were positive at the threshold derived on human tissue. Without CD3 measured on the same feline section it cannot be decided whether this sparse stain is appropriate, whether the threshold has to be recalibrated or whether the model has to be retrained. A paired feline H&E and CD3 cohort would allow these possibilities to be distinguished, and it would allow the unchanged generators, a local recalibration, a retraining on feline pairs and the direct classifier to be compared against measured CD3 in cats that were not used for any of these steps.

Our study has several limitations. The 20 generators originate from 8 deliberately chosen configurations, and all of them were trained on a single human dataset of 12 slides. The findings therefore describe this panel, and they do not show how human validation behaves for other methods. The public feline dataset contains no paired CD3 images. The feline endpoint thus measures the ranking of lymphocytes against the marks of pathologists on H&E, and its level depended on how the marks were assigned to nuclei (median AUROC 0.756 with the planned reference and 0.869 with the second, post hoc reference). For the canine data, cell-level correspondence could not be established, animal identifiers were missing and the pixel size had to be estimated, which is why the canine results are descriptive. Further, PSPStain was trained with a reduced budget, and ASP and PSPStain were each trained only once. Finally, the analysis plan was not externally registered, and several analyses are post hoc.

We evaluated 20 H&E-to-CD3 generators that were trained on human tissue. The model that was selected on human validation data ranked 19th in feline lymphocyte ranking. We further found that color normalization of the input changed which model was best, and that a nucleus classifier trained on the same labels ranked the feline lymphocytes better than the generators. Within this panel, validation on human tissue was thus an uncertain guide to the performance in cats, whereas a small amount of feline annotation was a more direct one. In this cohort, the marks of a single pathologist on one feline region were sufficient to select generators with a low median regret for lymphocyte ranking on held-out slides (post hoc). Whether these generators localize CD3 to the correct cells remains unresolved. The public feline dataset contains no paired CD3 images, so marker specificity in cats was not tested. A paired feline H&E and CD3 cohort would allow marker specificity to be measured directly, and it would show whether recalibration, feline-specific retraining or direct cell classification is of the greatest benefit in independent cats.

## Acknowledgements

The author thanks the groups that made their data public: Ounissi et al. for the human H&E and CD3 pairs,^22^ Wulcan and Keller for the feline image archive and the veterinary pathologists who annotated the biopsies,^23;24^ Zhang et al. for the HIT dataset ^9^ and Li et al. for MIST.^5^

## Declaration of conflicting interests

Anthropic provided usage credits to the PIs lab

## Funding

This work was supported by laboratory startup funds from the School of Veterinary Medicine, University of Wisconsin–Madison (to D.M.B.).

## Notes

### Competing Interest Statement

The author's laboratory received API credits from Anthropic as part of the AI for Science program. The author declares no other competing interests.

