## Supplemental for "Evaluating human-trained virtual CD3 immunohistochemistry in feline intestinal biopsies and canine lymphoma"


David Brundage, PhD

School of Veterinary Medicine, University of Wisconsin–Madison, Madison, WI, USA (D.M.B.)

David Brundage, brundage2@wisc.edu
2015 Linden Drive, Madison, WI 53706


This supplement gives the supplementary methods (Sections S1 to S5) and the supplementary results (Section S6 onwards). Every float states whether its content is prespecified or post hoc.

#### S1 Implementation details

**Pix2pix-family recipes A–F.** The pix2pix baseline[1] used a U-Net generator[2] with seven downsamplings, 64 base filters, instance normalization and dropout (A–E). Recipe F used a residual generator[3] with nine residual blocks, reflect padding and no dropout. The discriminator (B–F) was a conditional three-layer PatchGAN with 64 base filters on the concatenated H&E and CD3 images. The loss was a least-squares adversarial loss[4] plus $100\times$ L1 (A: L1 only). Optimiser: Adam, learning rate $2 \times 10^{-4}$, $\beta = (0.5, 0.999)$, constant for half of the 200 epochs and then decayed linearly to zero. Batches hold 4 random 256-pixel crops of the 512-pixel tiles with random $90^\circ$ rotations and flips. Stain jitter (C, E) acts on the H&E crop only: hematoxylin and eosin concentrations from Ruifrok–Johnston deconvolution[5] are scaled by $U(0.7, 1.3)$ and shifted by $U(-0.03, 0.03)$, contrast is scaled by $U(0.85, 1.15)$ and brightness by $U(0.9, 1.1)$, and a Gaussian blur ($\sigma \sim U(0.3, 1.0)$ pixels) is applied with probability 0.2. Zoom (D, E) rescales both images by a common factor $U(0.8, 1.25)$ before cropping. Run $s$ uses seed $20260923 + s$. The two pilot models (pilot B and pilot E) used the same hyperparameters and were trained before the analysis plan was fixed.

**ASP (G).** The MIST launcher of Li et al.,[6] which adapts PatchNCE[7] to paired data, was used with the authors' settings (six-block ResNet generator, five-layer discriminator, batch size 1) and three changes: 512-pixel tiles with 384-pixel random crops, 288 epochs (184,896 iterations for the final model, or 288 passes over 642 tiles) and periodic checkpoints. A training iteration was called saturated when both discriminator loss terms were below 0.01. The discriminator was saturated for most of the second half of training in 2 of the 4 cross-validation runs (shares of second-half iterations 0.992, 0.000, 0.985 and 0.388), whereas the final model was saturated only in epochs 2–42. The held-out area ICCs of the four fold models were 0.262, 0.904, 0.411 and 0.707 (pooled out-of-fold value 0.69), so the human estimate of ASP does not characterise its final model alone. Pooling the fold runs follows the prespecified procedure. PSPStain never saturated.

**PSPStain (H).** The official code of Chen et al.[8] was used with the authors' defaults, including the frozen segmentation network trained on BCI.[9] A local patch reduced memory use. The PSPStain release did not supply a CD3-specific auxiliary network. Training was capped at about 40 GPU-hours for the five runs: the final model received 38,400 iterations (240 epochs) on 384-pixel crops, 57% of the iteration budget stated in the PSPStain paper (80 epochs at batch size 4 on 3,396 BCI training pairs).

**DAB gate.** ASP and PSPStain joined the model population only if they produced DAB. At 50% of the training budget, 50 fixed training tiles were translated, and the run continued if the mean DAB-positive fraction of tissue reached 0.005 (ASP 0.087, PSPStain 0.119). The gate tests that DAB is produced, not that it is placed correctly. Table S1 gives the training status of every planned generator, including UNIStainNet,[10] which was not run because its UNI encoder weights were access-gated.

**Input preprocessing.** Images were resampled with Lanczos interpolation. Tissue was defined as gray level below 220 and HSV saturation above 0.04, with specks under 200 $\mu m^2$ removed and holes filled; background pixels were never changed. Reference statistics came from tissue pixels of the human H&E tiles. For Reinhard-style color transfer,[11] the mean and standard deviation of each color channel in tissue pixels were matched to the reference. Conversion back to RGB clips out-of-gamut values, which affected a small fraction of tissue pixels (about $2 \times 10^{-7}$ in the primary preprocessing condition). Macenko normalization[12] used $I_0 = 240$, angle percentiles 1 and 99 and an OD threshold of 0.15, with the reference stain matrix and maximum concentrations fitted on the human tiles. Histogram matching: per-channel matching of tissue pixels to the pooled human histogram.

**Readouts.** Color deconvolution used scikit-image 0.26.0 `rgb2hed`, and optical densities (OD) are in its units. The DAB and hematoxylin thresholds are Otsu thresholds[13] of OD over random tissue pixels of all 642 real CD3 tiles (DAB 0.0669) and H&E tiles (hematoxylin 0.0530); they depend on no model but include the slides held out in each fold (fold-specific thresholds: Section S17). CD3+ area is the DAB-positive fraction of the H&E tissue mask. Cells were detected as local maxima of a difference of Gaussians ($\sigma = 1$ and 4 μm) of hematoxylin plus DAB OD above 0.02, inside the IHC tissue mask; index and density readouts require at least 50 detected cells in both the real and the virtual image. Per-nucleus readouts average DAB OD in a disc of 2.64 μm effective radius (3 pixels at 0.88 μm/px). Human lymphocyte-like nuclei, used for the cell-level AUROC, the comparators and the fixed-nuclei index, are connected components of hematoxylin OD above the threshold with area 12–50 $\mu m^2$, solidity at least 0.9 and eccentricity at most 0.85; such a nucleus is CD3+ if its real DAB disc mean exceeds the DAB threshold.

**Feline processing.** One 450 μm window per slide, centered on the approximately 5,000 $\mu m^2$ region annotated by the pathologists,[14] was exported and resampled to the scale of each preprocessing condition. Nuclei were detected with StarDist 0.9.2[15] (pretrained `2D_versatile_he` model) at 0.25 μm/px. For the prespecified (centroid) reference, annotator marks were clustered by single linkage at about 3.5 μm. A cluster with marks from at least 6 of the 11 core annotators labels its nearest nucleus as a consensus lymphocyte if that nucleus lies within 3 μm; a nucleus is unmarked if no cluster centroid lies within 3 μm; a slide is eligible with at least 5 nuclei of each class. Single linkage chains marks across neighbouring lymphocytes: 311 of the 2,693 clusters have a mark more than 3 μm from their centroid, and 409 of the 2,646 unmarked nuclei lie within 3 μm of an individual mark. This motivated the post hoc individual-mark rules (Section S4) and the repaired reference (Section S3).

**Canine processing.** The HIT authors[16] report in their response to reviewers (item 6) that adjacent sections underwent two rounds of registration. The release does not specify the scanner or native pixel size. A value of 0.492 μm/px was estimated from nuclear diameters before any model was applied; the

**Supplemental Table S1:** Training status of every planned generator (supplement to Table 2 of the main text). All models translate H&E to CD3 and are trained only on the human same-section pairs (4-fold cross-validation by slide plus a final model on all slides; the final model is the one applied to cats and dogs). The prespecified primary population is recipes A–F (3 seeds each) plus G and H if they pass the gate (here 20 generators: six pix2pix-family variants plus ASP and PSPStain); the gate requires the virtual DAB-positive fraction of their own training tiles at 50% of the budget to reach 0.005. UNIStainNet (I) was planned but not run. Pilot checkpoints (italics) were evaluated before the analysis plan was fixed and are excluded from the primary population. Discriminator saturation by fold is a post hoc check.

| ID | What differs | Seeds | Budget per run | Status | Candidate panel |
| --- | --- | --- | --- | --- | --- |
| A | U-Net, L1 loss only (no discriminator) | 3 | 200 epochs (100 constant + 100 decay), batch 4, 256 px crops, last epoch | trained (final + 4 folds); 3/3 seeds evaluated | yes |
| B | pix2pix: U-Net + PatchGAN (LSGAN) + L1 | 3 | 200 epochs (100 constant + 100 decay), batch 4, 256 px crops, last epoch | trained (final + 4 folds); 3/3 seeds evaluated | yes |
| C | B + stain jitter | 3 | 200 epochs (100 constant + 100 decay), batch 4, 256 px crops, last epoch | trained (final + 4 folds); 3/3 seeds evaluated | yes |
| D | B + zoom augmentation | 3 | 200 epochs (100 constant + 100 decay), batch 4, 256 px crops, last epoch | trained (final + 4 folds); 3/3 seeds evaluated | yes |
| E | B + stain jitter + zoom | 3 | 200 epochs (100 constant + 100 decay), batch 4, 256 px crops, last epoch | trained (final + 4 folds); 3/3 seeds evaluated | yes |
| F | B with a ResNet-9 generator | 3 | 200 epochs (100 constant + 100 decay), batch 4, 256 px crops, last epoch | trained (final + 4 folds); 3/3 seeds evaluated | yes |
| G | ASP, MIST launcher hyperparameters | 1 | 288 epochs (216 + 72); final 184,896 iterations | gate passed (final 0.087 vs threshold 0.005 at epoch 144; folds 0.007–0.072); 5/5 runs trained; target metrics available; human evaluation available; discriminator saturated at the gate epoch in 3 of 4 folds and in the second half of training in 2 (post hoc) | yes |
| H | PSPStain, authors’ defaults | 1 | 240 epochs, 384 px crops; final 38,400 iterations (57% of the authors’ BCI budget; GPU cap ≈40 h) | final gate passed (0.119); 5/5 runs trained; target metrics available; human evaluation available | yes |
| I | UNIStainNet | – | – | not run; the upstream UNI encoder weights are access-gated | no |
| *pilot B* | *pilot checkpoint of recipe B (trained before the analysis plan was fixed)* | *1* | *200 epochs (100 constant + 100 decay), batch 4, 256 px crops, last epoch* | *flagged; results seen before the analysis plan was fixed* | *no (sensitivity only)* |
| *pilot E* | *pilot checkpoint of recipe E (trained before the analysis plan was fixed)* | *1* | *200 epochs (100 constant + 100 decay), batch 4, 256 px crops, last epoch* | *flagged; results seen before the analysis plan was fixed* | *no (sensitivity only)* |

plausible range across detectors and summary statistics is about 0.40–0.53 µm/px. Pairs were resampled to the scale of each preprocessing condition. Because the median residual shift between the paired images (phase correlation of the hematoxylin channels) exceeded the prespecified 2 µm, each pair was translated and cropped to its overlap. The human DAB threshold counts the weak, partly non-specific real canine DAB as positive. The in-domain baseline is recipe B trained on 512-pixel tiles of the HIT training split and scored on the test split with raw input.

**Comparators.** All comparators were evaluated out of fold by slide on the human nuclei (139,409 nuclei in tiles with at least 20% tissue), and fits on all human nuclei were applied to cats and dogs. *Nuclear-feature classifier*: hematoxylin and eosin OD mean and standard deviation in the disc, their means in the surrounding ring, the scale of the peak Laplacian-of-Gaussian response and the RGB disc means, standardised, with L2 logistic regression ($C = 1$, balanced class weights). *ResNet-18 nucleus classifier*: torchvision 0.26.0 ResNet-18[17] with ImageNet weights[18] (`IMAGENET1K_V1`) on 64-pixel patches resized to 128 pixels, class-weighted binary cross-entropy, Adam (learning rate $10^{-4}$), 10 epochs, flips and $90^\circ$ rotations, three seeds with averaged scores; a secondary variant adds the stain jitter of recipe C. *Foundation-model probe*: the class token of Midnight-12k[19] (`kaiko-ai/midnight`) concatenated with its mean patch token, with the same logistic regression. On dogs, where no per-nucleus reference exists, each comparator is read as the area of predicted-positive nuclei divided by tissue area and compared with real CD3+ area by Spearman correlation; predicted CD3+ nuclear density against real density is secondary.

**Ki-67 replication.** MIST tiles are 1,024 pixels at 0.4661 µm/px. The Ki-67 index of a tile is the percentage of detected nuclei whose disc-mean DAB exceeds the Ki-67 threshold (0.139, the Otsu threshold of per-nucleus DAB over a sample of training tiles). Nuclei are detected independently on the real and virtual images. The denominator includes all detected nuclei. Clinical breast Ki-67 scoring uses the nuclei of invasive tumour cells.[20] Tiles enter with at least 20% tissue and 50 detected cells in both images, and slide means average the tile indices of each slide. The MIST Ki-67 archive[6] contains 4,361 training pairs and 1,000 validation pairs. Both splits include the same 56 slides, with no shared tile filenames. We scored the released weights on 999 of the 1,000 validation pairs. ASP was also retrained with the launcher unchanged on 3,414 tiles from 44 slides and tested on the 12 held-out slides. The H&E-only comparator is a ridge regression of the tile index on four H&E features (mean and standard deviation of hematoxylin OD, nuclear density, mean eosin OD), with the penalty chosen by slide-grouped cross-validation. Its prespecified design is out of fold by slide over all 56 slides; fits matched to each ASP evaluation are also reported (Section S5).

**Hardware and software.** One NVIDIA RTX 4000 Ada GPU (20 GB), Python 3.11, PyTorch 2.11; StarDist ran on the CPU.

### S2 Statistical analysis

**Bootstrap and regret.** Each replicate of the two-level bootstrap draws models with replacement and one resample of units (human slides with their tiles, eligible feline slides, canine tiles) that is applied to every model; intervals for Kendall $\tau_b$ are percentiles of the 2,000 replicate values. Regret is the best model's target metric minus the chosen model's, and random-choice regret is the best minus the mean. The population-median model is the model with the median feline AUROC. Intervals over the 12 human slides are leave-one-slide-out jackknife-$t$ intervals on the Fisher-$z$ scale (ICC, correlations) or the logit scale (AUROC). An interval whose bound nearest its decision threshold lies within two Monte Carlo standard errors of that threshold, estimated from repeated bootstrap streams, is marked [§] as unresolved at the bootstrap size used.

**Few-shot selection.** Units are drawn without replacement, and ties among chosen models are averaged. When there are at most $2 \times 10^5$ subsets, all are enumerated. A value that varied by more than 0.01 across repeated draw streams is flagged as unstable (post hoc) and read from the exact enumeration or from the mean.

**Label-free proxies.** *Ensemble agreement*, an analogue of agreement-on-the-line,[21] is the Spearman correlation of a model's per-nucleus feline virtual DAB, or per-tile canine CD3+ area, with the leave-one-out mean of the other models. *Stain yield* is the fraction of feline nuclei with virtual DAB above the threshold. Our analogue of *kernel inception distance* (KID)[22] uses DINOv2 ViT-B/14 features[23] to compare virtual CD3 tiles with real human CD3 tiles. Its scale differs from KID computed with Inception features. A Mahalanobis distance of target H&E to the human training H&E in the same feature space (Ledoit–Wolf covariance)[24] describes the shift of each target unit.

**Preprocessing and recipe effects.** The sums-of-squares partitions are type-I sums of squares from a linear model with preprocessing condition, recipe and their interaction (residual: training run); they are descriptive and are not variance-component estimates. Recipe contrasts compare recipes A, C, D, E and F with B after averaging over runs (prespecified on the primary condition with Holm adjustment[25] over the five; post hoc and descriptive on the others): the feline contrast is the median per-slide AUROC difference with a slide bootstrap, the canine contrast the difference of ICCs with a tile bootstrap. Contrasts between a generator and a classifier use the median per-slide AUROC difference, with a slide bootstrap of 5,000 draws on cats and a distribution-free order-statistic interval on the human slides. The Ki-67 analysis reports the mean slide-level paired difference in index (virtual minus measured, in percentage points)[26] with its 95% bootstrap confidence interval, and image metrics from the ASP evaluation code.

### S3 Post hoc analyses: definitions

The analyses below were added after results had been seen. They are descriptive, use 95% intervals unless stated, carry no multiplicity adjustment and replace no prespecified result. They use the 20-model population unless stated. The fold-model, fold-specific threshold and combined-predictor analyses are defined with their results in Section S17.

**Repaired feline reference.** Each annotator's marks are assigned one-to-one to StarDist nuclei within 3 µm by minimum-cost bipartite matching, separately for each annotator and slide. The vote count of a nucleus is the number of core annotators with a mark assigned to it. A nucleus is *positive* with at least 6 core votes, *negative* when no individual mark of any annotator lies within 3 µm, and *uncertain* (not scored) otherwise. The compartment of a positive nucleus is the majority class of its assigned core marks. The matching is computational; no pathologist has reviewed a sample of its assignments.

**Endpoint matrix.** Kendall $\tau_b$ across models between four human source metrics and every target endpoint. Source metrics: tile CD3+ area ICC(A,1), the prespecified source metric; the cell-level AUROC of virtual DAB for real CD3+ against CD3− lymphocyte-like nuclei; tile CD3+ index ICC(A,1); and median tile structural similarity index (SSIM).[27] Target endpoints: feline pair-weighted and macro-average AUROC under the centroid and the repaired reference, overall and by compartment; canine area ICC, index ICC and Spearman correlation on color-matched and on raw input.

**Inference with few configurations.** The 20 models come from eight deliberately chosen configurations: the six pix2pix-family recipes A–F with 3 runs each, ASP and PSPStain. A hierarchical bootstrap resamples configurations, then runs within configurations, then human slides and target units. Because duplicated configurations add within-configuration pairs with little concordance, its replicates are centered closer to 0 than the estimate, and its coverage is unknown; basic, bias-corrected and configuration-only intervals are reported beside it. Further analyses are $\tau_b$ over the eight configuration means with an exact permutation $p$-value; selection frequency, in which the human slides are resampled 2,000 times, every source metric is recomputed and the regret of the selected model is evaluated at the full-data target values; removal of each model or configuration in turn; alternative 97.5% interval constructions for the primary $\tau_b$ (bias-corrected, BCa, basic, models-only) on replicates pooled over 1,000 bootstrap streams; and the difference in human area ICC between the selected model and the best model of another configuration.

**Few-shot selection.** The paired difference is few-shot regret minus human-metric regret on the same evaluation remainder (negative favours few-shot selection), over 1,000 draws or an exact enumeration, with the human selection either fixed at its full-data choice or drawn from its selection frequencies. Strata: positives in the lamina propria or in the epithelium; selection and evaluation slides from different laboratories or from the same laboratory; non-faded against faded slides; repaired labels; and joint choice of model and preprocessing condition. Intervals come from a unit-cluster bootstrap of the whole procedure (1,000 replicates of 200 draws), are conditional on the candidate models, and are suppressed when fewer than 90% of replicates are usable.

**Single-reader selection.** A model is chosen on one feline region with the marks of one of the 11 core annotators and scored by the pair-weighted AUROC against the consensus reference on all other eligible slides. On the selection slide, a nucleus is positive when it received a mark of this reader in the one-to-one matching of the repaired reference, and negative when no mark of this reader lies within 3 µm; other nuclei are not scored. A combination of reader and slide is used when it has at least 5 nuclei of each class. Regret is the AUROC of the best model on the remainder minus that of the chosen model, with ties averaged. The comparison values for the consensus on one region are enumerated over all eligible slides. The interval of the median resamples the selection slides and keeps the evaluation slides fixed, so it is conditional and too narrow. For a random choice, the share of regrets above 0.10 is taken over every combination of candidate and held-out slide.

**Slide weighting and reference reassignment.** The equal-slide-weighted endpoints are the mean and the median of the per-slide AUROCs over the eligible slides, in place of the pair-weighted AUROC. The reassignment counts compare the class of each region nucleus under the planned and the repaired reference.

**Comparators.** Thresholded metrics call a nucleus positive when a generator's virtual DAB disc mean exceeds the DAB threshold, or when a classifier's score exceeds the quantile of its human out-of-fold scores that matches the real human positive fraction (never tuned on a target). Calibration of classifier probabilities (Brier score, expected calibration error over 10 bins, recalibration slope) is reported after a prior correction from balanced training to the human prevalence. The intraepithelial compartment is scored for every model and comparator.

**Readouts.** The fixed-nuclei CD3+ index detects nuclei once on the H&E (lymphocyte-like nuclei, or all nuclei) and reads the same nuclei on real and virtual CD3, over tiles with at least 20% tissue and 50 fixed nuclei. The macro-average AUROC is the unweighted mean of per-slide AUROCs, reported beside the pair-weighted AUROC $\sum_s w_s \, \mathrm{AUROC}_s / \sum_s w_s$ with $w_s = n_{\mathrm{pos},s} \, n_{\mathrm{neg},s}$.

#### S4 Sensitivity analyses: definitions

Each primary statistic was recomputed under one variant at a time; results are in Section S9. *Specified before any model of the population was trained:* DAB threshold $\times 0.75$ and $\times 1.25$, on real and virtual images alike; cell-detection threshold $\times 0.75$ and $\times 1.25$ (index readouts); nucleus disc radius 2.0, 2.5 and 3.0 μm (rounded to whole pixels, and exact); feline unmarked radius 5 μm; feline matching radius 5 μm, alone and with the unmarked radius at 5 μm; consensus of at least 5 or at least 7 core annotators, and consensus counted over all annotation owners; slide eligibility of at least 3 nuclei per class; canine scale factors 0.9 and 1.1; canine tiles with a registration shift of at most 50 μm (1,620 tiles); the five non-primary preprocessing conditions; and two alternative populations (recipes A–F only; primary population plus the two pilot models). *Post hoc:* “unmarked” defined by distance to individual marks instead of cluster centroids; a milder variant that removes only nuclei with individual marks from at least 6 core annotators; and canine scale $\times 0.85$. The canine $\times 1.1$ scale and the Reinhard 0.80 μm/px condition use the same effective scale (model area ICCs differ by at most $3 \times 10^{-5}$) and are counted once. Rows labelled “pilot rule” in the results table repeat two matching-radius variants with the all-owner consensus and are shown for comparison only.

#### S5 Analysis plan and deviations

The analysis plan was fixed before any model of the population was trained. It specified the four analyses (selection by the human validation metric, selection with target annotations, comparison with direct classifiers, and the Ki-67 replication), their populations, the co-primary target metrics, an interpretation rule (Section S9), the secondary and sensitivity analyses, and the pilot repeat-training experiment. The plan was kept in the project log and was not externally registered. Results of the two pilot models and of the Ki-67 replication were known when it was written. No prespecified definition, rule or analysis was changed after results had been seen.

**Deviations.** (i) Feline consensus counts the 11 core annotators, as the plan’s text states; the pilot’s count over all 13 annotation owners became a sensitivity analysis (decided before training). (ii) Disc radii are rounded to whole pixels, so the primary disc has an effective radius of 2.64 μm. (iii) ASP and PSPStain were trained within the budgets reported here (Section S1); UNIStainNet was not run. (iv) Canine comparator readouts are rank-based, and their secondary density readout was computed after the main analysis. (v) KID uses DINOv2 features. (vi) For Ki-67, the H&E-only ridge comparator was first fitted on splits matched to each ASP evaluation; the result of the prespecified out-of-fold design is given in Section S16. (vii) The plan called for any sensitivity analysis that changed a primary conclusion to be reported in the main text. The outcome of the interpretation rule and its sensitivity readings are instead reported in Section S9, a reporting choice made after the results had been seen; the main text interprets the estimates and their intervals directly.

**Post hoc analyses.** All analyses added after results had been seen are defined in Sections S3, S4 and S17, together with the recipe contrasts on the non-primary preprocessing conditions and the few-shot stability flags (Section S2). Every float states whether its content is prespecified or post hoc.

**Supplemental Table S2:** Per-recipe results: mean over the 3 seeds (range over seeds in parentheses). Human metrics are out of fold (12 slides). Cat AUROC: within-slide AUROC of virtual DAB for consensus lymphocytes ($\geq 6$ of 11 core annotators) against unmarked nuclei, a test of lymphocyte ranking, not of T-cell specificity. Dog: tile CD3+ area ICC(A,1) of virtual against real CD3 on adjacent sections. Reinhard: input color-normalized to the human training H&E (primary arm); raw: unnormalized. The hematoxylin row ranks nuclei by hematoxylin intensity (no model). Pilot checkpoints in italics.

| Recipe | Human area ICC | Human cell AUROC | Cat AUROC Reinhard | Cat AUROC raw | Dog area ICC Reinhard | Dog area ICC raw |
| --- | --- | --- | --- | --- | --- | --- |
| A | 0.694 (0.684–0.702) | 0.738 (0.736–0.740) | 0.788 (0.785–0.791) | 0.665 (0.620–0.694) | 0.083 (0.058–0.109) | 0.388 (0.364–0.414) |
| B | 0.762 (0.729–0.784) | 0.734 (0.730–0.740) | 0.762 (0.754–0.771) | 0.622 (0.562–0.674) | 0.085 (0.083–0.088) | 0.361 (0.345–0.377) |
| C | 0.775 (0.751–0.806) | 0.723 (0.714–0.729) | 0.741 (0.699–0.768) | 0.638 (0.590–0.671) | 0.223 (0.209–0.251) | 0.316 (0.303–0.329) |
| D | 0.810 (0.797–0.822) | 0.718 (0.715–0.726) | 0.739 (0.696–0.776) | 0.578 (0.556–0.603) | 0.184 (0.133–0.276) | 0.545 (0.521–0.571) |
| E | 0.818 (0.806–0.829) | 0.694 (0.686–0.700) | 0.726 (0.664–0.758) | 0.599 (0.504–0.668) | 0.358 (0.303–0.398) | 0.448 (0.423–0.464) |
| F | 0.858 (0.856–0.860) | 0.767 (0.763–0.771) | 0.649 (0.644–0.654) | 0.659 (0.653–0.665) | 0.253 (0.226–0.273) | 0.355 (0.347–0.369) |
| A–F, median (range) | 0.802 (0.684–0.860) | 0.730 (0.686–0.771) | 0.756 (0.644–0.791) | 0.642 (0.504–0.694) | 0.209 (0.058–0.398) | 0.373 (0.303–0.571) |
| G1 (ASP) | 0.691 | 0.757 | 0.696 | 0.652 | 0.199 | 0.238 |
| H1 (PSPStain) | 0.854 | 0.666 | 0.758 | 0.753 | 0.292 | 0.325 |
| Hematoxylin only | – | 0.608 | 0.683 | 0.697 | – | – |
| *pilot B* | *0.789* | *0.730* | *0.751* | *0.617* | *0.087* | *0.407* |
| *pilot E* | *0.778* | *0.716* | *0.630* | *0.551* | *0.412* | *0.475* |

### S6 Per-model and per-recipe results

Table S2 summarizes each recipe over its training runs, Table S3 lists every model and Figure S1 plots five metrics per recipe. Feline values in this section use the prespecified centroid reference. The examples in Figure 3 of the main text were chosen by fixed rules that use no target-domain model output. Cat: among eligible pinch biopsies not graded faded, out of focus or crushed, the slide with the most consensus lymphocytes. Dog: among test tiles with at least 60% tissue and a registration shift of at most $10\,\mu\mathrm{m}$, the tile whose real CD3+ area is nearest the median. Human: among tiles of a held-out slide with at least 50% tissue and real CD3+ area in the top quartile, the tile whose area error for model B1 is nearest that model's median error.

Figure S2 shows the pilot repeat-training experiment (prespecified, informative only). Single training runs of one recipe differed on cats by more than the two pilot recipes differed on average, so one run per recipe cannot rank the recipes.

### S7 Statistical precision and selection stability

The 20 models are repeated runs of eight related configurations, so the two-level bootstrap may understate their dependence. The replicates of the post hoc hierarchical bootstrap (Section S3) were centered closer to 0 than the estimate (cats: mean replicate $\tau_b$ $-0.407$ against $-0.51$), and its coverage is unknown. With the pilot models joined to their recipes, the feline $\tau_b$ was $-0.42$ [$-0.75$, 0.23].

Figure S3 and Table S4 resample the 12 human slides and record which model each human source metric would select. The area ICC selected F2 in a fraction 0.259 of resamples, PSPStain in 0.304 and a model of recipe F in 0.630. The resampled selection had a mean feline regret of 0.104 [0.034, 0.147], and its regret was at most that of a random choice in a fraction 0.322 of resamples.

### S8 Robustness of the primary estimate

These post hoc estimates complement the primary results in Table 3 of the main text.

**Supplemental Table S3:** Results for every model (prespecified analyses). *Human*: out of fold over 12 slides; area and index ICC(A,1) over 600 tiles, with a 95% jackknife-$t$ CI for the area ICC; cell-level AUROC over 139,409 nuclei. *Feline*: within-slide AUROC of consensus lymphocytes against unmarked nuclei on color-matched (Reinhard) input, over 98 slides, with 95% slide-bootstrap CIs; this measures lymphocyte ranking, not feline T-cell specificity. *Canine*: tile CD3+ area ICC(A,1) against paired CD3 over 1,746 tiles (tile bootstrap; optimistic, because HIT has no dog identifiers). *: human-selected model. †: pilot model, outside the primary population.

| Model | Human area ICC (tile, OOF) | Human index ICC (tile, OOF) | Human cell AUROC (cell, OOF) | Feline AUROC (Reinhard 0.88) | Canine area ICC (Reinhard 0.88) |
| --- | --- | --- | --- | --- | --- |
| A1 | 0.70 [0.36, 0.88] | 0.28 | 0.74 | 0.79 [0.74, 0.83] | 0.08 [0.06, 0.10] |
| A2 | 0.70 [0.34, 0.88] | 0.28 | 0.74 | 0.79 [0.74, 0.83] | 0.11 [0.08, 0.13] |
| A3 | 0.68 [0.32, 0.87] | 0.27 | 0.74 | 0.79 [0.74, 0.83] | 0.06 [0.04, 0.08] |
| B1 | 0.73 [0.42, 0.89] | 0.32 | 0.74 | 0.76 [0.72, 0.80] | 0.08 [0.06, 0.10] |
| B2 | 0.78 [0.47, 0.92] | 0.43 | 0.73 | 0.75 [0.71, 0.80] | 0.09 [0.07, 0.11] |
| B3 | 0.77 [0.44, 0.92] | 0.40 | 0.73 | 0.77 [0.72, 0.81] | 0.08 [0.06, 0.10] |
| C1 | 0.77 [0.46, 0.91] | 0.37 | 0.73 | 0.76 [0.71, 0.80] | 0.21 [0.17, 0.25] |
| C2 | 0.81 [0.57, 0.92] | 0.48 | 0.71 | 0.77 [0.72, 0.81] | 0.21 [0.17, 0.25] |
| C3 | 0.75 [0.55, 0.87] | 0.39 | 0.73 | 0.70 [0.66, 0.73] | 0.25 [0.22, 0.29] |
| D1 | 0.80 [0.51, 0.93] | 0.46 | 0.73 | 0.78 [0.73, 0.82] | 0.14 [0.12, 0.17] |
| D2 | 0.82 [0.55, 0.94] | 0.53 | 0.72 | 0.70 [0.65, 0.74] | 0.28 [0.25, 0.30] |
| D3 | 0.81 [0.56, 0.93] | 0.51 | 0.71 | 0.74 [0.70, 0.79] | 0.13 [0.11, 0.16] |
| E1 | 0.81 [0.60, 0.91] | 0.54 | 0.70 | 0.76 [0.71, 0.80] | 0.30 [0.27, 0.34] |
| E2 | 0.83 [0.62, 0.93] | 0.57 | 0.69 | 0.66 [0.63, 0.70] | 0.40 [0.36, 0.43] |
| E3 | 0.82 [0.64, 0.91] | 0.55 | 0.70 | 0.76 [0.72, 0.80] | 0.38 [0.34, 0.41] |
| F1 | 0.86 [0.70, 0.94] | 0.68 | 0.77 | 0.65 [0.62, 0.69] | 0.23 [0.19, 0.26] |
| F2* | 0.86 [0.72, 0.93] | 0.70 | 0.76 | 0.65 [0.62, 0.68] | 0.27 [0.23, 0.31] |
| F3 | 0.86 [0.68, 0.94] | 0.71 | 0.77 | 0.64 [0.61, 0.68] | 0.26 [0.22, 0.29] |
| G1 | 0.69 [0.20, 0.91] | 0.38 | 0.76 | 0.70 [0.67, 0.73] | 0.20 [0.16, 0.23] |
| H1 | 0.85 [0.65, 0.94] | 0.67 | 0.67 | 0.76 [0.71, 0.80] | 0.29 [0.26, 0.33] |
| pilot B† | 0.79 [0.47, 0.93] | 0.43 | 0.73 | 0.75 [0.70, 0.79] | 0.09 [0.06, 0.11] |
| pilot E† | 0.78 [0.50, 0.91] | 0.42 | 0.72 | 0.63 [0.59, 0.66] | 0.41 [0.38, 0.45] |

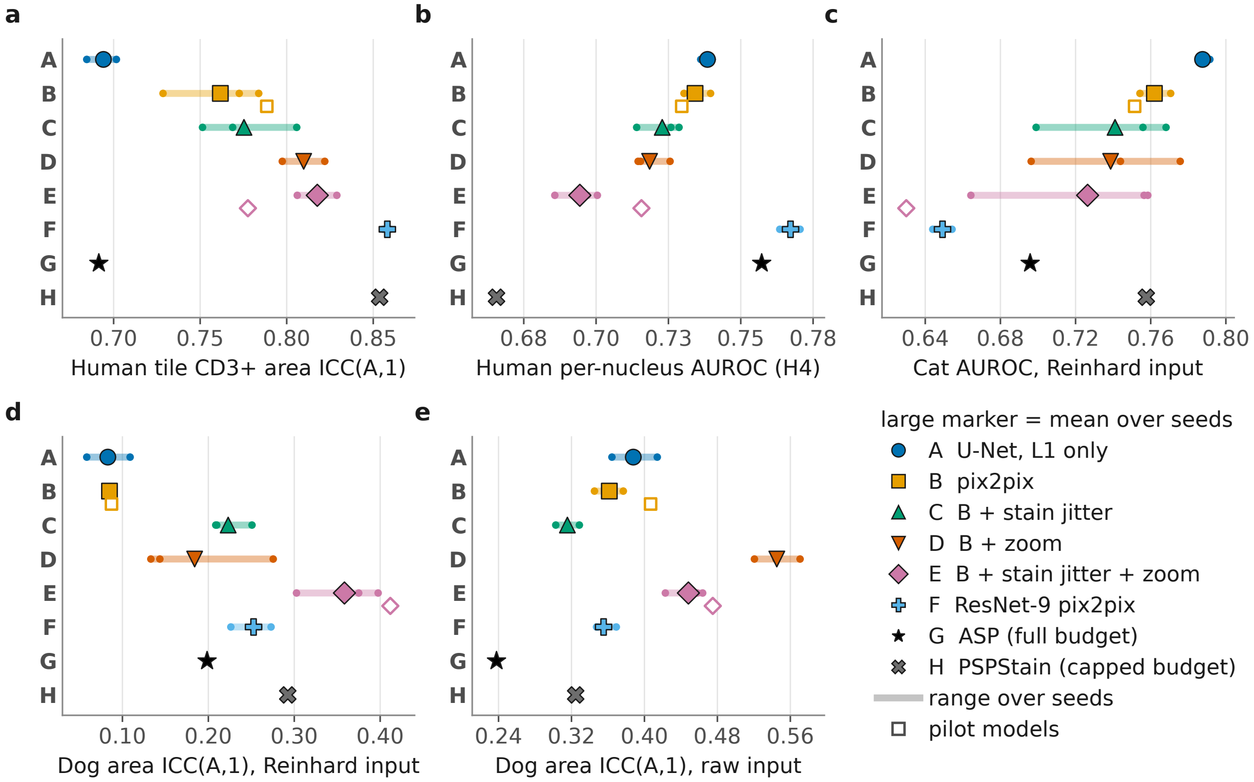



**Supplemental Figure S1:** The six pix2pix-family recipes (A–F) and the two published methods (G, ASP; H, PSPStain) on five metrics (prespecified analyses). Higher is better, and each panel has its own scale. Large markers: mean over the 3 runs of a recipe; bars: range; small dots: individual runs; open markers: pilot models. (a) Human tile CD3+ area ICC(A,1), the metric used for selection; (b) human cell-level AUROC; (c) feline within-slide AUROC; (d, e) canine tile CD3+ area ICC(A,1) on color-matched and on raw input. No configuration leads on every metric.

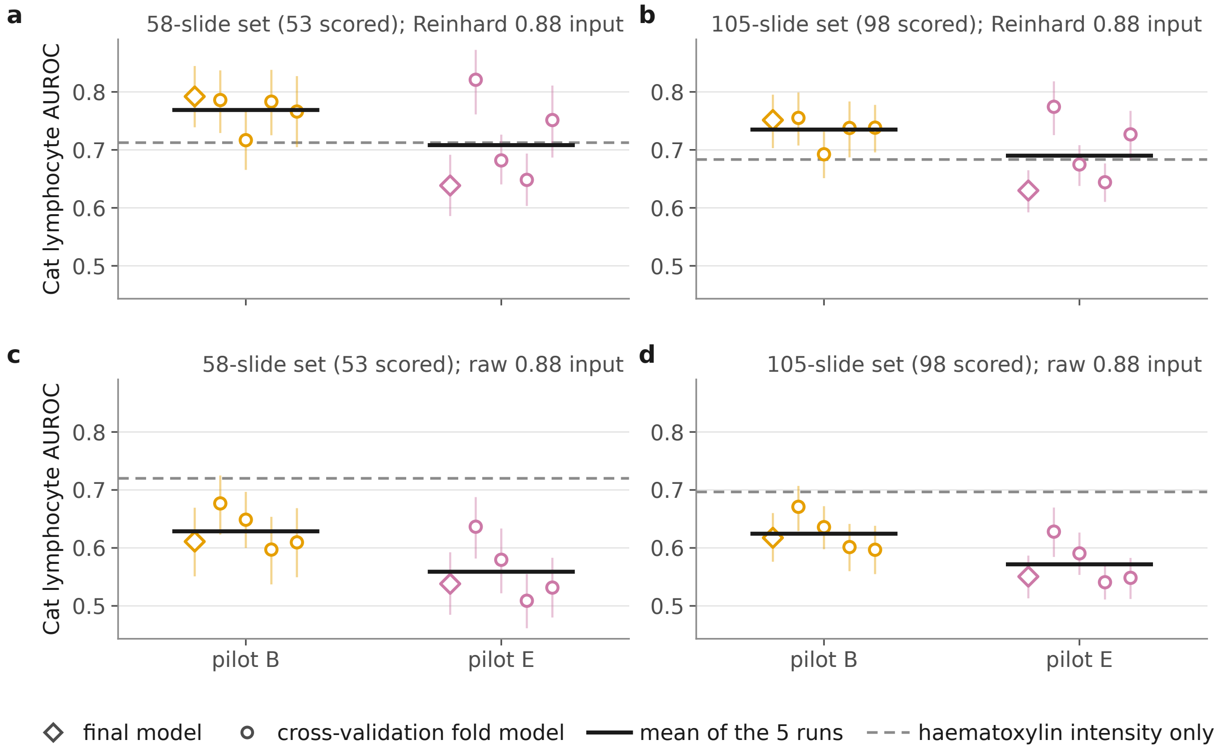


**Supplemental Figure S2:** Pilot repeat-training experiment. Each pilot recipe (B and E) has a final model (diamond) and four cross-validation fold models (circles), scored with the primary feline readout (95% slide-bootstrap CIs) on the 58-slide pilot set (a, c) and the 105-slide set (b, d), with color-matched (a, b) and raw (c, d) input. Black bar: mean of the five runs; dashed line: hematoxylin intensity alone. On color-matched input the largest range within one recipe (0.182 and 0.144) exceeded the mean gap between the recipes (0.061 and 0.045).

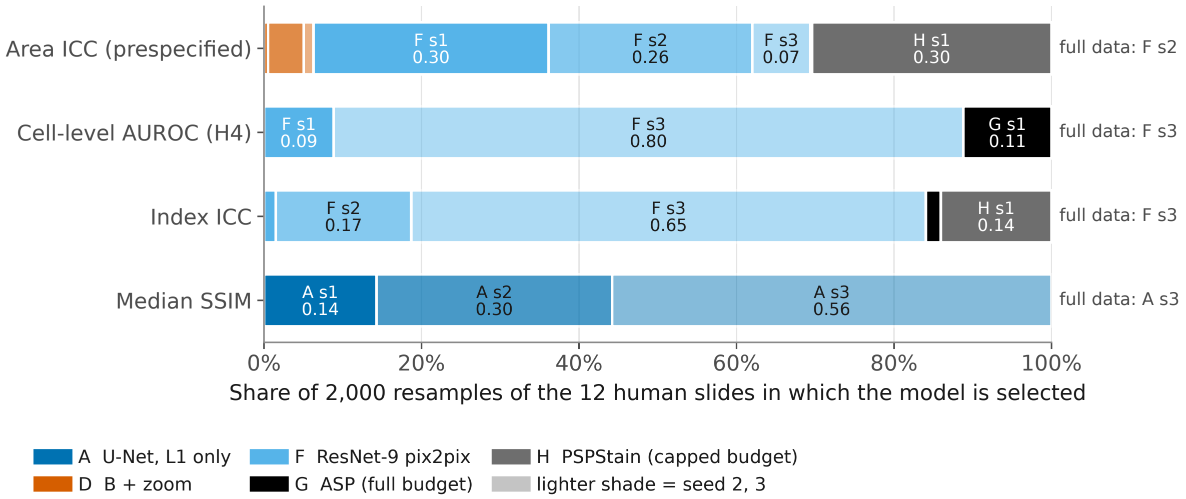


**Supplemental Figure S3:** Selection stability over resampled human slides (post hoc). Share of 2,000 resamples of the 12 human slides in which each of the 20 models has the best value of each human source metric. Color: configuration; lighter shades: second and third runs. Right: the model each metric selects on the full data.

**Supplemental Table S4:** Selection frequency over resampled human slides (post hoc; 2,000 resamples). Regret: the best model's target metric minus the selected model's, with the target computed on all target units, so the intervals (2.5th and 97.5th percentiles) reflect human-side selection variability only. $P(\text{regret} \leq \text{random pick})$: fraction of resamples in which the selected model's regret is at most the expected regret of a random choice. * model selected by the area ICC on the full data. Dogs: descriptive.

| | Selection by the human source metric | | | |
|---|---|---|---|---|
| | Area ICC | Cell AUROC | Index ICC | SSIM |
| Full-data pick | F2 | F3 | F3 | A3 |
| Same pick in resamples | 0.26 | 0.80 | 0.65 | 0.56 |
| *Selection frequency by model (models selected in $\geq$0.5% of resamples by any metric)* | | | | |
| A1 | 0.00 | 0.00 | 0.00 | 0.14 |
| A2 | 0.00 | 0.00 | 0.00 | 0.30 |
| A3 | 0.00 | 0.00 | 0.00 | 0.56 |
| D1 | 0.01 | 0.00 | 0.00 | 0.00 |
| D2 | 0.05 | 0.00 | 0.00 | 0.00 |
| D3 | 0.01 | 0.00 | 0.00 | 0.00 |
| F1 | 0.30 | 0.09 | 0.01 | 0.00 |
| F2* | 0.26 | 0.00 | 0.17 | 0.00 |
| F3 | 0.07 | 0.80 | 0.65 | 0.00 |
| G1 | 0.00 | 0.11 | 0.02 | 0.00 |
| H1 | 0.30 | 0.00 | 0.14 | 0.00 |
| *Selection frequency by method* | | | | |
| Recipe A | 0.00 | 0.00 | 0.00 | 1.00 |
| Recipe B | 0.00 | 0.00 | 0.00 | 0.00 |
| Recipe C | 0.00 | 0.00 | 0.00 | 0.00 |
| Recipe D | 0.06 | 0.00 | 0.00 | 0.00 |
| Recipe E | 0.00 | 0.00 | 0.00 | 0.00 |
| Recipe F | 0.63 | 0.89 | 0.84 | 0.00 |
| ASP (G) | 0.00 | 0.11 | 0.02 | 0.00 |
| PSPStain (H) | 0.30 | 0.00 | 0.14 | 0.00 |
| *Regret of the resampled selection, mean [2.5th, 97.5th percentile]; P(regret $\leq$ random pick)* | | | | |
| Cats, centroid labels | 0.104 [0.034, 0.147] | 0.141 [0.096, 0.147] | 0.129 [0.034, 0.147] | 0.004 [0.000, 0.006] |
| P(regret $\leq$ random) | 0.32 | 0.00 | 0.14 | 1.00 |
| Cats, repaired labels | 0.137 [0.034, 0.207] | 0.194 [0.115, 0.207] | 0.177 [0.034, 0.207] | 0.003 [0.000, 0.005] |
| P(regret $\leq$ random) | 0.32 | 0.00 | 0.14 | 1.00 |
| Dogs, area ICC | 0.136 [0.105, 0.171] | 0.149 [0.139, 0.199] | 0.133 [0.105, 0.171] | 0.321 [0.289, 0.339] |
| P(regret $\leq$ random) | 0.98 | 0.89 | 0.98 | 0.00 |

*Configuration-level estimates.* Over the means of the 8 configurations (six recipe means, ASP, PSPStain), the feline $\tau_b$ was $-0.36$ (exact two-sided permutation $p$ 0.28), $-0.14$ without recipe F ($p$ 0.77) and $-1.00$ over the six pix2pix-family recipe means A–F alone ($p$ 0.003). The canine $\tau_b$ over the 8 configuration means was 0.50 ($p$ 0.11). The permutation $p$-values treat the eight deliberately chosen configurations as the units.

*Near-tie in the human metric.* The selected model led PSPStain, the best model outside recipe F, on the human area ICC by 0.006 (jackknife SE 0.021). Over 200,000 resamples of the human slides, the area ICC selected a model of recipe F in a fraction 0.650 and PSPStain in 0.288.

*Source rank of ASP.* The human estimate of ASP pools fold runs with a saturated discriminator (Section S1). ASP ranks 19 of 20 on the human metric; at any other source rank the feline $\tau_b$ would lie between $-0.64$ and $-0.49$ (dogs: 0.46 to 0.55).

*Visible DAB on cats.* At the DAB threshold, ASP and PSPStain called 0.43 and 0.37 of consensus lymphocytes positive, against at most 0.10 for the 18 models of recipes A–F, whose feline virtual stains therefore showed little visible DAB. With binary calls at this threshold in place of the continuous readout, the feline $\tau_b$ was 0.200. On the human tiles, the $\tau_b$ between the human area ICC and the DAB-positive fraction a model produced was 0.737, so the human metric favoured the models that painted more DAB.

### S9 Prespecified interpretation rule and its outcome

The analysis plan fixed a categorical interpretation rule for the primary analysis before any model of the population was trained. It is reported here as the prespecified record. The main text does not use it: its categories are not statistical tests, and it has no category for an interval of $\tau_b$ that lies entirely below 0.

**The rule.** The rule is applied to each target separately, to Kendall $\tau_b$ between the human tile CD3+ area ICC(A,1) and the co-primary target metric with its 97.5% two-level percentile bootstrap CI. (1) If the CI includes 0 and the regret of the human-selected model is not below the random-choice regret: “human held-out validation did not select models that transfer”. (2) If the lower CI bound exceeds 0.3: “source metrics carry information about transfer”. (3) Otherwise: estimates only. Regrets are compared on point estimates, and a bound equal to 0 counts as including 0. For the comparison with direct classifiers, the plan stated that if the ResNet-18 nucleus classifier scored at least as high as the virtual stain, the paper would say so plainly. For the pilot repeat-training experiment, it stated that a spread within recipes as large as the gap between recipes would be read as transfer that is unstable across runs.

**Outcome.** Table S5 gives the outcome for each population and target. For cats the 97.5% CI included 0 ($\tau_b$ $-0.51$, CI $[-0.81, 0.03]$) and the regret of the human-selected model (0.142) was not below the random-choice regret (0.058), so the first category applied. The difference between the two regrets was 0.084 (95% CI $[-0.041, 0.113]$), so the regret condition holds on point estimates only. For dogs the lower bound (0.16) was below 0.3 and the human-selected regret (0.125) was below the random-choice regret (0.195), so the third category applied. For the 18 models of recipes A–F alone, the feline interval lay entirely below 0 ($[-0.86, -0.10]$), which the rule places in the third category; with the pilot models added, the readings were those of the primary population. Because the feline upper bound lies close to 0, the bootstrap was repeated in 1,000 independent streams: 68% of them gave the first category and 32% the third, and the interval from the pooled replicates was $[-0.80, 0.01]$.

On cats, the virtual stain minus the ResNet-18 nucleus classifier (median per-slide AUROC difference) was $-0.214$ ($[-0.253, -0.194]$) for the human-selected model and $-0.074$ ($[-0.106, -0.049]$) for the population-median model (C1). The plan named both cases. A lower AUROC does not show that a

**Supplemental Table S5:** The prespecified categorical interpretation rule for the primary analysis and its outcome (supplementary record). The analysis plan fixed three rows, applied per population and target to Kendall's $\tau_b$ with its 97.5% two-level percentile CI: row 1, the CI includes 0 and the regret of the human-selected model is not below the random-choice regret (point estimates); row 2, the lower bound exceeds 0.3; row 3, anything else, reported as estimates. The rows are not statistical tests, and an interval entirely below 0 falls under row 3. Row: at the study's bootstrap stream (2,000 replicates, prespecified seed). P(row 1), P(row 3): share of 1,000 independent bootstrap streams of the prespecified size giving that row; converged CI and row: all streams pooled. The deciding upper bound of the primary cat interval has a Monte Carlo SD of 0.019 across streams. Counted sensitivity variants (Table S6) whose row differs from the primary row: 6 of 26 for the cat target and 3 of 12 for the dog target. Deleting one generator from the primary cat panel gives row 3 for 5 of the 20 deletions at the study stream; with converged bounds, 6 deletions give row 3 (resolved), 2 are not resolved and 1 lies exactly at the threshold (post hoc; Section S9). Regret: chosen / random, point estimates.

| Population | Target | $\tau_b$ [97.5% CI] | Regret | Row (study stream) | P(row 1) / P(row 3) | Converged CI | Converged row |
| --- | --- | --- | --- | --- | --- | --- | --- |
| Primary, 20 generators | Cats | −0.51 [−0.81, 0.03] | 0.142 / 0.058 | row 1, no selection | 0.68 / 0.32 | [−0.80, 0.01] | row 1 |
| | Dogs | 0.51 [0.16, 0.77] | 0.125 / 0.195 | row 3, estimates only | 0.00 / 1.00 | [0.14, 0.78] | row 3 |
| A–F only, 18 models | Cats | −0.66 [−0.86, −0.10] | 0.142 / 0.057 | row 3, estimates only | 0.00 / 1.00 | [−0.87, −0.12] | row 3 |
| | Dogs | 0.56 [0.09, 0.82] | 0.125 / 0.200 | row 3, estimates only | 0.00 / 1.00 | [0.10, 0.83] | row 3 |
| Primary plus the two pilots | Cats | −0.42 [−0.75, 0.05] | 0.142 / 0.062 | row 1, no selection | 1.00 / 0.00 | [−0.74, 0.05] | row 1 |
| | Dogs | 0.44 [0.06, 0.73] | 0.139 / 0.205 | row 3, estimates only | 0.00 / 1.00 | [0.05, 0.73] | row 3 |

virtual stain carries no information beyond the classifier; the combined predictor of Section S17 addresses incremental discrimination.

**Sensitivity analyses.** Table S6 repeats the primary analysis under every sensitivity analysis (definitions in Section S4), with the rule's reading of each. On cats, 6 of the 22 prespecified variants gave a different reading: four (recipes A–F alone, DAB threshold ×0.75, unmarked radius 5 µm, and matching plus unmarked radius 5 µm) through an interval below 0, and the two raw-input conditions because $\tau_b$ was near 0 (−0.09 and −0.05) and the human-selected regret fell below the random-choice regret. No post hoc variant gave a different reading. On dogs, 3 of the 11 prespecified variants gave the first category: the two raw-input conditions and the Macenko condition. For 10 prespecified feline variants ([§]) the reading is not resolved at the prespecified bootstrap size.

**Single deletions and interval constructions (post hoc).** The largest change in the feline $\tau_b$ from removing one model was −0.11 (G1). Without ASP, $\tau_b$ was −0.61 (97.5% CI from pooled replicates [−0.84, −0.08]), and without PSPStain −0.54 ([−0.83, −0.02]); both give the third category, so the first-category reading depends on both published methods being in the panel. Without recipe F the human metric selects H1, whose regret (0.034) is below the random-choice regret (0.043); $\tau_b$ was then −0.34 ([−0.74, 0.26]). On dogs no single deletion changed the reading. The two-level replicates of the feline $\tau_b$ were centered closer to 0 than the estimate (mean −0.460 against −0.51), and on the pooled replicates the other 97.5% constructions excluded 0: bias-corrected [−0.83, −0.07], BCa [−0.81, −0.03], basic [−1.00, −0.21] and models-only [−0.82, −0.06]. Which construction covers better with 20 related models is unknown.

### S10 Endpoints and readouts

Figure S4 and Table S7 relate four human source metrics to every target endpoint across the 20 models (post hoc; definitions in Section S3). Among the human metrics themselves, area ICC against index ICC

**Supplemental Table S6:** The primary analysis under every sensitivity analysis: Kendall $\tau_b$ between the human tile CD3+ area ICC(A,1) and the target metric, with its 97.5% two-level percentile bootstrap CI (2,000 replicates), and the human-selected and best models. Status: prespecified, post hoc, or pilot rule (all-owner consensus, shown for comparison). “Changes?”: whether the interpretation rule gives a different reading than for the primary analysis; “(not counted)”: pilot-rule or duplicate row. [§]: reading not resolved at the prespecified bootstrap size. Canine CIs come from a tile bootstrap and are optimistic.

| Variant | Target | Status | $\tau_b$ [97.5% CI] | Selected / best | Changes? |
| --- | --- | --- | --- | --- | --- |
| population:pop18 | feline | prespec. | −0.66 [−0.86, −0.10] | F2 / A2 | yes |
| population:pop18 | canine | prespec. | 0.56 [0.09, 0.82] | F2 / E2 | no |
| population:primary+pilot | feline | prespec. | −0.42 [−0.75, 0.05] | F2 / A2 | no |
| population:primary+pilot | canine | prespec. | 0.44 [0.06, 0.73] | F2 / pilot E | no |
| DAB threshold ×0.75 | feline | prespec. | −0.57 [−0.82, −0.07] | F2 / A2 | yes |
| DAB threshold ×0.75 | canine | prespec. | 0.39 [−0.03, 0.69] | F2 / E3 | no |
| DAB threshold ×1.25 | feline | prespec. | −0.45 [−0.80, 0.08] | F2 / A2 | no |
| DAB threshold ×1.25 | canine | prespec. | 0.48 [0.09, 0.78] | F2 / E2 | no |
| disc radius 2.0 µm (exact-radius disc) | feline | prespec. | −0.51 [−0.79, 0.05] | F2 / A2 | no |
| disc radius 3.0 µm (exact-radius disc) | feline | prespec. | −0.55 [−0.80, 0.01] | F2 / A2 | no[§] |
| disc radius 2.5 µm (exact-radius disc; the primary uses the rounded 3 px = 2.64 µm) | feline | prespec. | −0.51 [−0.80, 0.05] | F2 / A2 | no |
| disc radius 2.0 µm nominal, rounded to 2 px = 1.76 µm at 0.88 µm/px | feline | prespec. | −0.46 [−0.80, 0.07] | F2 / A2 | no |
| disc radius 3.0 µm nominal, rounded to 3 px = 2.64 µm = the primary disc (no-op) | feline | prespec. | −0.51 [−0.81, 0.03] | F2 / A2 | no (not counted)[§] |
| unmarked radius 5 µm | feline | prespec. | −0.53 [−0.80, −0.01] | F2 / A2 | yes[§] |
| matching radius 5 µm | feline | prespec. | −0.51 [−0.81, 0.02] | F2 / A2 | no[§] |
| matching and unmarked radius 5 µm | feline | prespec. | −0.56 [−0.81, −0.01] | F2 / A2 | yes[§] |
| matching radius 5 µm [pilot rule: all-annotator consensus, not the primary core basis] | feline | pilot rule | −0.51 [−0.81, 0.02] | F2 / A2 | no (not counted)[§] |
| matching and unmarked radius 5 µm [pilot rule: all-annotator consensus, not the primary core basis] | feline | pilot rule | −0.55 [−0.81, −0.02] | F2 / A2 | yes (not counted)[§] |
| consensus ≥ 6 counting all annotators (pilot rule) | feline | prespec. | −0.51 [−0.81, 0.02] | F2 / A2 | no[§] |
| consensus ≥ 5 core annotators | feline | prespec. | −0.49 [−0.81, 0.04] | F2 / A2 | no[§] |
| consensus ≥ 7 core annotators | feline | prespec. | −0.49 [−0.80, 0.04] | F2 / A2 | no |
| consensus ≥ 5 all annotators | feline | prespec. | −0.51 [−0.81, 0.00] | F2 / A2 | no[§] |
| consensus ≥ 7 all annotators | feline | prespec. | −0.49 [−0.79, 0.02] | F2 / A2 | no[§] |
| eligibility ≥ 3 per class | feline | prespec. | −0.51 [−0.79, 0.00] | F2 / A2 | no[§] |
| unmarked = no individual mark within 3 µm (post hoc) | feline | post hoc | −0.56 [−0.82, 0.01] | F2 / A2 | no[§] |
| LP compartment, unmarked = no individual mark within 3 µm (post hoc) | feline | post hoc | −0.48 [−0.81, 0.03] | F2 / A2 | no |
| IEL compartment, unmarked = no individual mark within 3 µm (post hoc) | feline | post hoc | −0.44 [−0.76, 0.10] | F2 / A1 | no |
| unmarked excludes nuclei with individual marks of ≥ 6 core annotators within 3 µm (post hoc, milder) | feline | post hoc | −0.53 [−0.81, 0.01] | F2 / A2 | no[§] |
| canine scale ×0.9 | canine | prespec. | 0.53 [0.16, 0.78] | F2 / E2 | no |
| canine scale ×1.1 | canine | prespec. | 0.49 [0.15, 0.77] | F2 / E2 | no |
| canine scale ×0.85, post hoc | canine | post hoc | 0.51 [0.16, 0.77] | F2 / E2 | no |
| canine tiles with registration shift ≤ 50 µm | canine | prespec. | 0.53 [0.15, 0.77] | F2 / E2 | no |
| input arm Raw 0.88 | feline | prespec. | −0.09 [−0.47, 0.38] | F2 / H1 | yes |
| input arm Raw 0.88 | canine | prespec. | 0.16 [−0.25, 0.51] | F2 / D2 | yes |
| input arm Macenko 0.88 | feline | prespec. | −0.40 [−0.74, 0.09] | F2 / A2 | no |
| input arm Macenko 0.88 | canine | prespec. | 0.15 [−0.27, 0.56] | F2 / D2 | yes |
| input arm Histogram 0.88 | feline | prespec. | −0.45 [−0.74, 0.01] | F2 / A2 | no[§] |
| input arm Histogram 0.88 | canine | prespec. | 0.32 [−0.09, 0.70] | F2 / G1 | no |
| input arm Reinhard 0.80 | feline | prespec. | −0.47 [−0.80, 0.09] | F2 / A2 | no |
| input arm Reinhard 0.80 | canine | prespec. | 0.49 [0.15, 0.77] | F2 / E2 | no (not counted) |
| input arm Raw 0.80 | feline | prespec. | −0.05 [−0.46, 0.37] | F2 / H1 | yes |
| input arm Raw 0.80 | canine | prespec. | 0.23 [−0.22, 0.58] | F2 / D2 | yes |

**Supplemental Table S7:** Values of Figure S4 (post hoc). Kendall $\tau_b$ over the 20 models; second line: 95% hierarchical percentile bootstrap CI. Bold: the prespecified primary cells. §: relation of the CI to 0 not resolved at the bootstrap size used. Cats: 98 slides, Reinhard input; centroid, prespecified reference; repaired, post hoc reference; macro, mean of per-slide AUROCs. Dogs: descriptive (tile bootstrap). Cells must not be selected or contrasted by whether their CI excludes 0.

| | Human source metric (12 human slides) | | | |
| --- | --- | --- | --- | --- |
| Target endpoint | Area ICC | Cell AUROC | Index ICC | SSIM |
| *Cats (98 slides): lymphocyte-ranking AUROC* | | | | |
| All nuclei, centroid labels (prespecified) | **−0.51** | −0.09 | −0.55 | 0.22 |
| | [−0.79, 0.19] | [−0.67, 0.60] | [−0.83, 0.10] | [−0.47, 0.68] |
| All nuclei, repaired labels (post hoc) | −0.54 | −0.04 | −0.58 | 0.23 |
| | [−0.82, 0.17] | [−0.69, 0.62] | [−0.86, 0.09] | [−0.49, 0.70] |
| Macro AUROC, centroid labels | −0.57 | −0.01 | −0.59 | 0.28 |
| | [−0.80, 0.16] | [−0.63, 0.65] | [−0.84, 0.08] | [−0.47, 0.66] |
| Macro AUROC, repaired labels | −0.54 | −0.02 | −0.58 | 0.23 |
| | [−0.80, 0.16] | [−0.67, 0.65] | [−0.85, 0.08] | [−0.49, 0.67] |
| LP positives, centroid labels | −0.47 | −0.11 | −0.52 | 0.17 |
| | [−0.81, 0.23] | [−0.69, 0.61] | [−0.84, 0.18] | [−0.52, 0.66] |
| LP positives, repaired labels | −0.47 | −0.11 | −0.52 | 0.17 |
| | [−0.80, 0.21] | [−0.70, 0.60] | [−0.85, 0.17] | [−0.53, 0.68] |
| IEL positives, centroid labels | −0.32 | −0.14 | −0.29 | 0.09 |
| | [−0.68, 0.35] | [−0.64, 0.56] | [−0.69, 0.37] | [−0.46, 0.62] |
| IEL positives, repaired labels | −0.43 | −0.08 | −0.49 | 0.23 |
| | [−0.76, 0.24] | [−0.72, 0.56] | [−0.79, 0.17] | [−0.51, 0.70] |
| *Dogs (1,746 tiles; descriptive)* | | | | |
| Area ICC, Reinhard (prespecified) | **0.51§** | −0.33 | 0.57 | −0.60 |
| | [0.01, 0.83] | [−0.78, 0.32] | [0.04, 0.84] | [−0.85, −0.01] |
| Area ICC, raw input | 0.16 | −0.19 | 0.09 | −0.19 |
| | [−0.41, 0.64] | [−0.69, 0.39] | [−0.44, 0.56] | [−0.61, 0.52] |
| Spearman (area), Reinhard | 0.39 | −0.29 | 0.47 | −0.53 |
| | [−0.13, 0.74] | [−0.68, 0.38] | [−0.11, 0.77] | [−0.82, 0.05] |
| Spearman (area), raw input | −0.04 | −0.07 | −0.13 | −0.03 |
| | [−0.55, 0.50] | [−0.53, 0.46] | [−0.61, 0.38] | [−0.54, 0.49] |
| Index ICC, Reinhard | 0.43 | −0.27 | 0.49 | −0.51 |
| | [−0.15, 0.78] | [−0.70, 0.35] | [−0.08, 0.80] | [−0.80, 0.08] |
| Index ICC, raw input | 0.32 | −0.01 | 0.25 | −0.22 |
| | [−0.29, 0.72] | [−0.54, 0.60] | [−0.31, 0.68] | [−0.69, 0.39] |

gave $\tau_b$ 0.89 [0.52, 1.00], area ICC against SSIM −0.55 [−0.93, 0.12], and the cell-level AUROC against SSIM 0.60 [−0.02, 0.89].

Table S8 compares index definitions on the human same-section pairs. An index read on fixed lymphocyte-like nuclei, detected once on the H&E, agreed less with real CD3 than the prespecified per-image index (median tile ICC over the models 0.25 against 0.47). With these nuclei the mean real index was 15.4% and the virtual index of the human-selected model 11.3% (tile bias −4.1 percentage points, [−7.6, −0.5]). With all H&E nuclei as the fixed set, the median tile ICC was 0.62. These columns compare index definitions, not the isolated effect of fixing the nuclei. For the feline AUROC, the macro-average and the pair-weighted AUROC ranked the models alike ($\tau_b$ 0.89 under the centroid reference and 0.96 under the repaired reference).

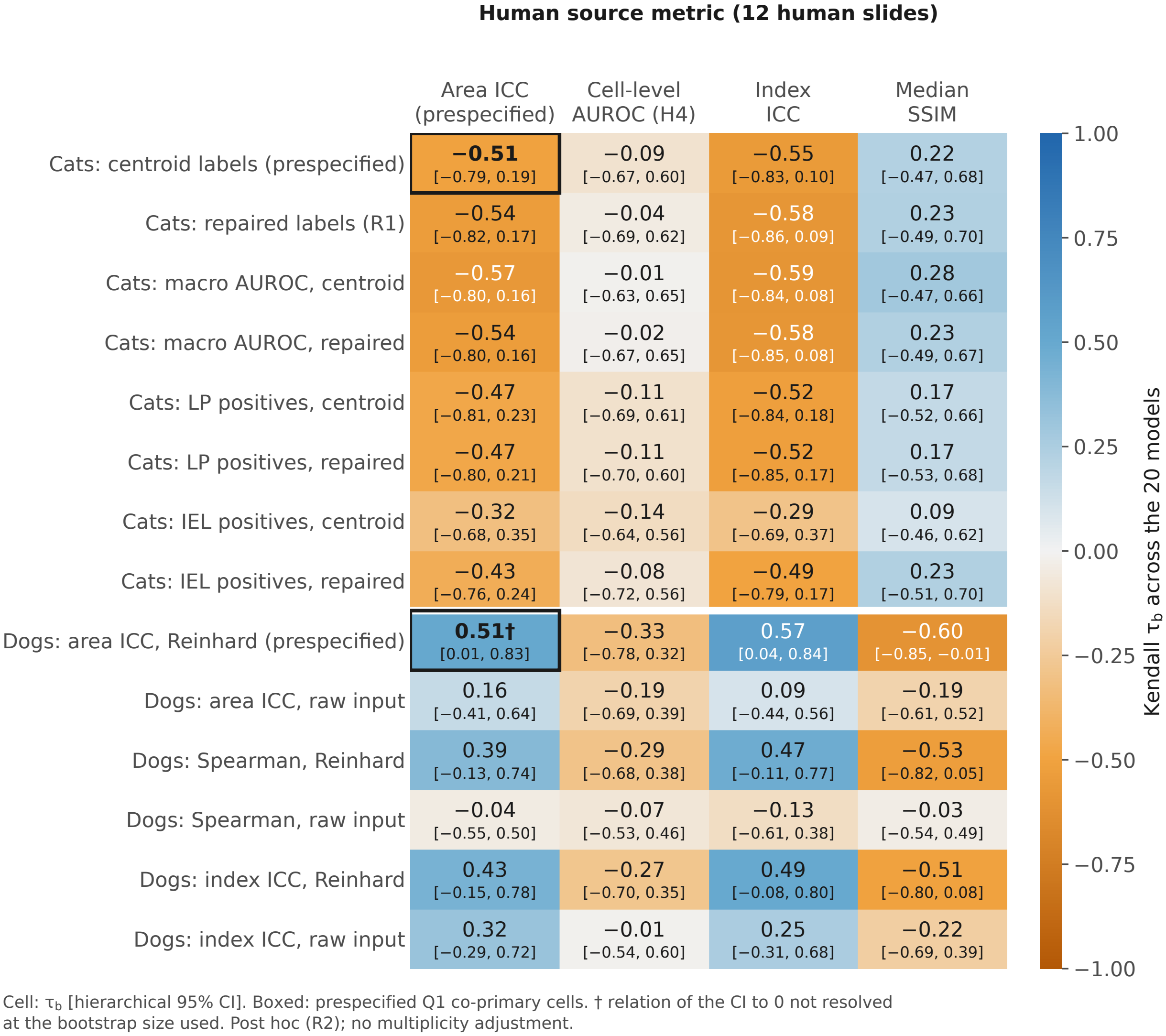


**Supplemental Figure S4:** Endpoint matrix (post hoc). Kendall $\tau_b$ across the 20 models between human source metrics (columns; out of fold, 12 slides) and target endpoints (rows), with 95% hierarchical bootstrap CIs, whose coverage is unknown (Section S7). Boxed: the prespecified primary cells (Table 3 of the main text). †: relation of the CI to 0 not resolved at the bootstrap size used. LP, lamina propria; IEL, intraepithelial. Dogs: descriptive. No multiplicity adjustment. Values in Table S7.

**Supplemental Table S8:** CD3 index readouts on the human same-section pairs (post hoc). Fixed-nuclei index: nuclei detected once on the H&E (lymphocyte-like nuclei, or all nuclei) and read on both the real and the virtual CD3. Prespecified index: nuclei detected separately on each IHC image. ICC(A,1) over tiles, out of fold, with 95% jackknife-$t$ CIs (12 slides). Mean index: real / virtual tile means of the lymphocyte-like index. * human-selected model; † pilot model.

| | Area ICC | CD3 index: tile ICC(A,1) | | | Mean index (%) |
|---|---|---|---|---|---|
| Model | (prespec.) | Per-image DoG (prespec.) | Fixed, lymphocyte-like | Fixed, all nuclei | real / virtual |
| A1 | 0.70 | 0.28 [0.04, 0.49] | 0.22 [−0.05, 0.46] | 0.49 [0.12, 0.74] | 15.4 / 2.2 |
| A2 | 0.70 | 0.28 [0.04, 0.49] | 0.22 [−0.05, 0.46] | 0.48 [0.11, 0.74] | 15.4 / 2.2 |
| A3 | 0.68 | 0.27 [0.03, 0.48] | 0.21 [−0.06, 0.45] | 0.47 [0.10, 0.73] | 15.4 / 2.1 |
| B1 | 0.73 | 0.32 [0.02, 0.57] | 0.21 [−0.10, 0.48] | 0.51 [0.12, 0.76] | 15.4 / 4.3 |
| B2 | 0.78 | 0.43 [−0.08, 0.76] | 0.26 [−0.13, 0.58] | 0.60 [0.12, 0.85] | 15.4 / 7.2 |
| B3 | 0.77 | 0.40 [−0.01, 0.69] | 0.24 [−0.09, 0.53] | 0.57 [0.12, 0.82] | 15.4 / 5.4 |
| C1 | 0.77 | 0.37 [−0.05, 0.68] | 0.21 [−0.14, 0.52] | 0.53 [0.08, 0.80] | 15.4 / 5.5 |
| C2 | 0.81 | 0.48 [0.00, 0.78] | 0.25 [−0.12, 0.56] | 0.60 [0.17, 0.84] | 15.4 / 7.1 |
| C3 | 0.75 | 0.39 [0.06, 0.65] | 0.22 [−0.06, 0.47] | 0.54 [0.21, 0.76] | 15.4 / 6.3 |
| D1 | 0.80 | 0.46 [−0.02, 0.76] | 0.22 [−0.11, 0.51] | 0.63 [0.18, 0.86] | 15.4 / 8.0 |
| D2 | 0.82 | 0.53 [0.14, 0.78] | 0.28 [−0.02, 0.54] | 0.68 [0.31, 0.87] | 15.4 / 7.5 |
| D3 | 0.81 | 0.51 [0.18, 0.74] | 0.27 [0.01, 0.49] | 0.66 [0.33, 0.84] | 15.4 / 6.9 |
| E1 | 0.81 | 0.54 [0.15, 0.79] | 0.24 [−0.03, 0.47] | 0.64 [0.29, 0.84] | 15.4 / 7.4 |
| E2 | 0.83 | 0.57 [0.13, 0.82] | 0.25 [−0.05, 0.51] | 0.67 [0.29, 0.86] | 15.4 / 7.2 |
| E3 | 0.82 | 0.55 [0.18, 0.79] | 0.28 [0.01, 0.51] | 0.66 [0.35, 0.84] | 15.4 / 7.3 |
| F1 | 0.86 | 0.68 [0.33, 0.87] | 0.46 [0.12, 0.71] | 0.73 [0.47, 0.88] | 15.4 / 11.2 |
| F2* | 0.86 | 0.70 [0.35, 0.88] | 0.46 [0.12, 0.70] | 0.74 [0.51, 0.88] | 15.4 / 11.3 |
| F3 | 0.86 | 0.71 [0.36, 0.89] | 0.50 [0.13, 0.74] | 0.74 [0.47, 0.89] | 15.4 / 11.6 |
| G1 | 0.69 | 0.38 [−0.06, 0.70] | 0.26 [−0.08, 0.55] | 0.50 [0.00, 0.80] | 15.4 / 10.0 |
| H1 | 0.85 | 0.67 [0.18, 0.89] | 0.25 [−0.15, 0.58] | 0.65 [0.28, 0.85] | 15.4 / 20.7 |
| pilot B† | 0.79 | 0.43 [0.03, 0.71] | 0.27 [−0.07, 0.54] | 0.61 [0.17, 0.84] | 15.4 / 6.8 |
| pilot E† | 0.78 | 0.42 [0.00, 0.72] | 0.19 [−0.12, 0.46] | 0.57 [0.13, 0.82] | 15.4 / 5.7 |
| Median of the 20 | | 0.47 | 0.25 | 0.62 | |
| $\tau_b$ vs per-image index | | | 0.63 | 0.87 | |
| $\tau_b$ vs area ICC | | | 0.59 | 0.89 | |

**Supplemental Table S9:** The two feline reference definitions (Reinhard input). AUROCs, ranks, $\tau_b$ and regrets use the same 98 eligible slides; the nucleus counts in the first row are over all 104 analyzed slides. Centroid reference (prespecified, primary): a mark cluster with marks from at least 6 of the 11 core annotators labels the nearest nucleus a consensus lymphocyte; unmarked nuclei have no mark-cluster centroid within 3 µm. Repaired reference (post hoc): each annotator's marks are matched one-to-one to nuclei; positive = at least 6 core annotators, negative = no individual mark within 3 µm, other nuclei are not scored. The core annotators are inferred to be the pathologists; the computed assignments have not been reviewed by a pathologist. The AUROC level depends on the reference definition; the direction of any bias relative to true lymphocyte status is unknown. AUROC: pair-weighted within-slide, 95% slide-cluster percentile bootstrap; rank among the 20 generators (1 = best); $\tau_b$: two-level percentile bootstrap. Per-model values are in Table S10.

| Quantity | Centroid reference (prespecified) | Repaired reference (post hoc) |
| --- | --- | --- |
| Scored region nuclei, all 104 analyzed slides: positive / negative (not scored) | 1,331 / 2,646 (1,257) | 1,651 / 2,238 (1,345) |
| Generator AUROC, median [range] over the 20 | 0.756 [0.644, 0.791] | 0.869 [0.701, 0.908] |
| F2 (human-selected): AUROC [95% CI]; rank | 0.649 [0.616, 0.681]; 19 | 0.719 [0.685, 0.751]; 19 |
| C1 (population-median model): AUROC [95% CI]; rank | 0.756 [0.708, 0.798]; 11 | 0.871 [0.849, 0.891]; 10 |
| ResNet-18 classifier (3-seed mean): AUROC [95% CI] | 0.849 [0.802, 0.885] | 0.931 [0.913, 0.946] |
| $\tau_b$ [97.5% CI] | −0.51 [−0.81, 0.03] | −0.54 [−0.83, 0.02] |
| Regret: human-selected / random choice | 0.142 / 0.058 | 0.189 / 0.072 |
| Rank agreement between the references, $\tau_b$ over the 20 generators | 0.91 | |

### S11 Feline reference labels

Table S9 summarizes the prespecified centroid reference and the post hoc repaired reference (definition in Section S3), and Table S10 gives the matching failures, the cross-classification of nuclei and every model's AUROC under both. The median AUROC over the 20 models was 0.756 under the centroid reference and 0.869 under the repaired one. This difference shows that the absolute level depends on the reference definition, not the direction of bias in either: label errors can affect models differently, and the repaired reference leaves uncertain nuclei unscored, which can make the ranking task easier.

### S12 Label and pixel-size sensitivity

Figure S5 compares the centroid reference with the two post hoc individual-mark rules, and Figure S6 shows the assumed canine pixel sizes. Under the individual-mark rules the feline $\tau_b$ was −0.56 and −0.53, against −0.51 under the centroid rule, with the same selected and best models.

### S13 Preprocessing conditions and recipe contrasts

Table S11 summarizes the population under every prespecified preprocessing condition (arm), and Table S12 gives the recipe contrasts against plain pix2pix (B). The contrasts were prespecified on the primary condition (Reinhard, 0.88 µm/px). Because the canine contrasts depended on the preprocessing, they were also computed on every other condition as a post hoc descriptive analysis.

**Supplemental Table S10:** Repaired feline reference labels (post hoc). Top: marks and matching failures on all 104 exported slides. Middle: region nuclei by class, repaired (rows) against centroid (columns). Bottom: pair-weighted within-slide AUROC over 98 slides with 95% slide-bootstrap CIs, and rank among the 20 models (1 = best); the last line gives Kendall $\tau_b$ against the human area ICC with its two-level 97.5% CI. * human-selected model; † pilot model.

| | | | | |
|---|---|---|---|---|
| *Marks and matching failures (Reinhard 0.88, all slides)* | | | | |
| Marks (all annotators) | 19,929 | | 13 annotators, 11 core; 104 slides | |
| Detection or matching failure | 663 (3.3%) | | 88 slides; no nucleus within 3 µm | |
| Lost to the one-to-one conflict | 173 (0.9%) | | 44 slides | |
| Assigned to a context nucleus | 130 | | outside the region; not scored | |
| Mark outside the annotated region | 86 | | mark position outside the circle; overlaps the rows above | |
| Consensus split by the assignment | 5 | | 5 slides | |
| Same-annotator pairs <2 µm | 26 | | diagnostic; none removed | |
| *Region nuclei by class: repaired (rows) vs centroid rule (columns)* | | | | |
| | Consensus | Unmarked | Indeterminate | Total |
| Repaired positive | 1,307 | 247 | 97 | 1,651 |
| Repaired negative | 1 | 2,237 | 0 | 2,238 |
| Repaired uncertain | 23 | 162 | 1,160 | 1,345 |
| Total | 1,331 | 2,646 | 1,257 | 5,234 |
| *Pair-weighted AUROC (98 slides) by reference* | | | | |
| Model | Centroid (prespec.) | Repaired (post hoc) | Difference | Rank (centroid / repaired) |
| A1 | 0.785 [0.736, 0.830] | 0.903 [0.884, 0.920] | 0.117 | 3 / 3 |
| A2 | 0.791 [0.744, 0.834] | 0.908 [0.890, 0.924] | 0.116 | 1 / 1 |
| A3 | 0.786 [0.740, 0.828] | 0.904 [0.885, 0.921] | 0.118 | 2 / 2 |
| B1 | 0.761 [0.717, 0.802] | 0.878 [0.857, 0.898] | 0.117 | 7 / 7 |
| B2 | 0.754 [0.707, 0.799] | 0.874 [0.851, 0.894] | 0.119 | 12 / 9 |
| B3 | 0.771 [0.724, 0.813] | 0.883 [0.861, 0.903] | 0.112 | 5 / 6 |
| C1 | 0.756 [0.708, 0.798] | 0.871 [0.849, 0.891] | 0.115 | 11 / 10 |
| C2 | 0.768 [0.720, 0.811] | 0.885 [0.865, 0.902] | 0.117 | 6 / 5 |
| C3 | 0.699 [0.659, 0.735] | 0.804 [0.778, 0.829] | 0.105 | 14 / 14 |
| D1 | 0.776 [0.727, 0.819] | 0.889 [0.867, 0.909] | 0.113 | 4 / 4 |
| D2 | 0.696 [0.655, 0.735] | 0.782 [0.752, 0.807] | 0.086 | 15 / 16 |
| D3 | 0.744 [0.698, 0.786] | 0.847 [0.816, 0.874] | 0.104 | 13 / 13 |
| E1 | 0.756 [0.709, 0.800] | 0.868 [0.846, 0.888] | 0.112 | 10 / 11 |
| E2 | 0.664 [0.626, 0.701] | 0.745 [0.714, 0.772] | 0.080 | 17 / 17 |
| E3 | 0.758 [0.716, 0.799] | 0.864 [0.841, 0.885] | 0.106 | 8 / 12 |
| F1 | 0.654 [0.622, 0.687] | 0.722 [0.693, 0.750] | 0.068 | 18 / 18 |
| F2* | 0.649 [0.616, 0.681] | 0.719 [0.685, 0.751] | 0.070 | 19 / 19 |
| F3 | 0.644 [0.607, 0.682] | 0.701 [0.660, 0.740] | 0.057 | 20 / 20 |
| G1 | 0.696 [0.667, 0.726] | 0.793 [0.766, 0.819] | 0.097 | 16 / 15 |
| H1 | 0.758 [0.715, 0.795] | 0.874 [0.857, 0.890] | 0.117 | 9 / 8 |
| pilot B† | 0.751 [0.705, 0.793] | 0.864 [0.838, 0.888] | 0.113 | |
| pilot E† | 0.630 [0.594, 0.663] | 0.700 [0.671, 0.730] | 0.071 | |
| Median of the 20 | 0.756 | 0.869 | | $\tau_b = 0.91$ |
| $\tau_b$ (97.5% CI) | −0.51 [−0.81, 0.03] | −0.54 [−0.83, 0.02] | | |

**Supplemental Table S11:** Target performance under each preprocessing condition (prespecified; 20 models). Median [range] over models. “Hematoxylin”: within-slide AUROC of hematoxylin intensity under the same condition (no model); “> hem.”: models whose feline AUROC exceeds it. $\tau_b$: human source metric against the target metric, with the two-level percentile bootstrap 97.5% CI. 0.88 and 0.80 are working resolutions in µm/px. Canine CIs ignore clustering within dogs.

| | Feline AUROC | | | | Canine area ICC | |
|---|---|---|---|---|---|---|
| Input arm | Median [range] | Hematoxylin | > hem. | $\tau_b$ [97.5% CI] | Median [range] | $\tau_b$ [97.5% CI] |
| Reinhard 0.88 (primary) | 0.76 [0.64, 0.79] | 0.68 | 16/20 | −0.51 [−0.81, 0.03] | 0.21 [0.06, 0.40] | 0.51 [0.16, 0.77] |
| Raw 0.88 | 0.65 [0.50, 0.75] | 0.70 | 1/20 | −0.09 [−0.47, 0.38] | 0.37 [0.24, 0.57] | 0.16 [−0.25, 0.51] |
| Macenko 0.88 | 0.75 [0.67, 0.78] | 0.72 | 12/20 | −0.40 [−0.74, 0.09] | 0.22 [0.14, 0.50] | 0.15 [−0.27, 0.56] |
| Histogram 0.88 | 0.77 [0.69, 0.80] | 0.71 | 19/20 | −0.45 [−0.74, 0.01] | 0.04 [0.01, 0.12] | 0.32 [−0.09, 0.70] |
| Reinhard 0.80 | 0.76 [0.64, 0.79] | 0.73 | 13/20 | −0.47 [−0.80, 0.09] | 0.18 [0.03, 0.38] | 0.49 [0.15, 0.77] |
| Raw 0.80 | 0.64 [0.50, 0.77] | 0.75 | 1/20 | −0.05 [−0.46, 0.37] | 0.31 [0.21, 0.56] | 0.23 [−0.22, 0.58] |

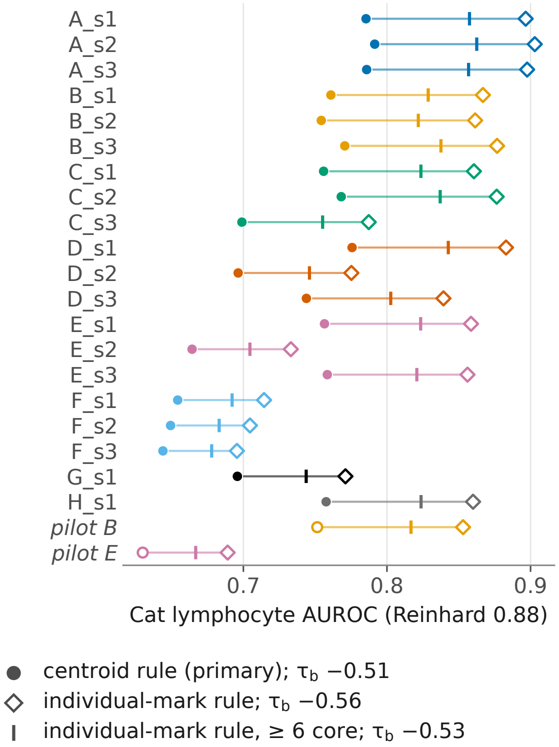


**Supplemental Figure S5:** Feline AUROC of each model under three definitions of the unmarked (negative) class: the prespecified centroid rule (filled circles), the post hoc individual-mark rule (diamonds) and its milder variant (ticks). Kendall $\tau_b$ against the human area ICC was $-0.51$, $-0.56$ and $-0.53$, respectively. The pilot models are plotted but not included in $\tau_b$.

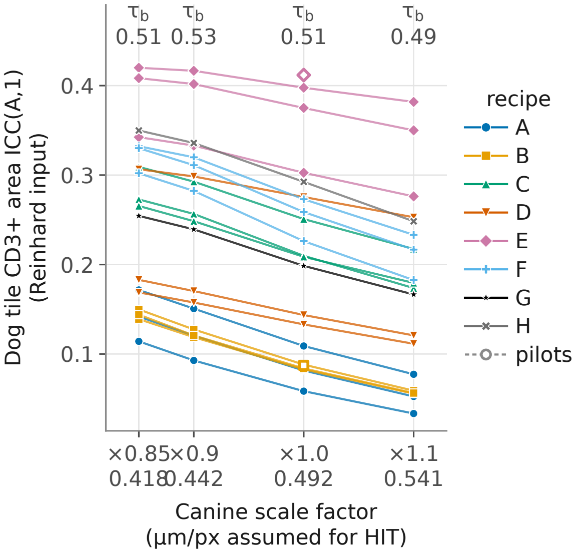


**Supplemental Figure S6:** Canine tile CD3+ area ICC(A,1) of each model on color-matched input at three assumed pixel sizes: the estimate (0.492 µm/px) and the prespecified rescalings by $\times 0.9$ and 1.1. ICC levels move with scale. Kendall $\tau_b$ against the human metric was 0.53 ([0.16, 0.78]) at $\times 0.9$, 0.51 ([0.16, 0.77]) at $\times 1.0$ and 0.49 ([0.15, 0.77]) at $\times 1.1$ (97.5% CIs); a post hoc $\times 0.85$ scale gave 0.51.

**Supplemental Table S12:** Recipe contrasts against plain pix2pix (B) under every preprocessing condition, averaged over runs (recipes A–F, 18 models). Cat: median per-slide difference in within-slide AUROC (slide bootstrap). Dog: difference in tile CD3+ area ICC(A,1) (tile bootstrap; optimistic). *95% CI excludes 0. Reinhard 0.88 rows are the prespecified secondary analysis (Holm adjustment over the five); the other rows are post hoc and descriptive.

| | Cat: AUROC difference vs B | | | | | Dog: area ICC difference vs B | | | | |
|---|---|---|---|---|---|---|---|---|---|---|
| Input arm | A−B | C−B | D−B | E−B | F−B | A−B | C−B | D−B | E−B | F−B |
| Reinhard 0.88 (primary) | 0.020* | −0.022* | −0.030* | −0.041* | −0.133* | −0.002 | 0.138* | 0.099* | 0.273* | 0.168* |
| Raw 0.88 | 0.040* | 0.007 | −0.042* | −0.026 | 0.036* | 0.026* | −0.046* | 0.184* | 0.087* | −0.006 |
| Macenko 0.88 | 0.032* | 0.000 | −0.033* | −0.019* | −0.072* | 0.038* | 0.075* | 0.282* | 0.211* | −0.005 |
| Histogram 0.88 | 0.015* | −0.010* | −0.021* | −0.028* | −0.068* | 0.003* | 0.025* | 0.014* | 0.033* | 0.024* |
| Reinhard 0.80 | 0.017* | −0.028* | −0.017* | −0.033* | −0.135* | −0.003 | 0.133* | 0.105* | 0.279* | 0.154* |
| Raw 0.80 | 0.031* | 0.012 | −0.025* | −0.039* | 0.036 | 0.028* | −0.009 | 0.226* | 0.142* | 0.016 |

**Supplemental Table S13:** Few-shot selection regret by the number $k$ of annotated target units (prespecified; 20 models; 1,000 draws per $k$). Few-shot: the model with the best target metric on $k$ units is scored on the remainder, and its regret is taken against the best model on the remainder. Human metric: regret of choosing by the human area ICC on the same remainders. Random: expected regret of a random choice, i.e. the mean regret over all candidates on the same remainder. [§] value unstable across repeated draws: the exact enumeration is given where it exists; otherwise read the mean.

| | | Few-shot selection | | | Human metric | Random |
|---|---|---|---|---|---|---|
| Target | $k$ | Median | P90 | Mean | Regret | Regret |
| Feline (slides) | 1 | 0.031 | 0.104 | 0.039 | 0.142 | 0.058 |
| | 2 | 0.018 | 0.049[§] | 0.028 | 0.142 | 0.058 |
| | 3 | 0.017 | 0.049 | 0.023 | 0.142 | 0.058 |
| | 5 | 0.007 | 0.039 | 0.017 | 0.142 | 0.058 |
| | 10 | 0.007 | 0.039 | 0.012 | 0.142 | 0.058 |
| | 20 | 0.000 | 0.020 | 0.006 | 0.143 | 0.058 |
| Canine (tiles) | 5 | 0.108 | 0.209[§] | 0.102 | 0.125 | 0.195 |
| | 10 | 0.106 | 0.142[§] | 0.078 | 0.125 | 0.195 |
| | 20 | 0.023 | 0.127 | 0.061 | 0.125 | 0.195 |
| | 50 | 0.000 | 0.127 | 0.033 | 0.124 | 0.195 |

### S14 Few-shot selection and label-free proxies

Table S13 gives the prespecified few-shot regret, Figure S7 and Table S14 the post hoc paired differences from selection by the human metric, and Table S15 the prespecified label-free proxies. A feline unit is the one annotated region of a slide with its multi-annotator reference. In Figure 5 of the main text, open squares mark 90th-percentile values that were unstable across repeated draws (canine $k = 5$ and 10: 0.209 and 0.142), and a + marks an exact enumeration over all subsets (feline $k = 2$, 90th percentile 0.049).

### S15 Comparators

Table S16 gives every prespecified comparator score and contrast (plotted in Figure 6 of the main text), Table S17 the post hoc thresholded per-nucleus metrics and Table S18 the intraepithelial compartment under both feline references.

*Canine in-domain baseline.* The 1,595 eligible HIT training pairs were registered, resampled to 0.88 µm/px and cut into nonoverlapping 512-pixel crops. After filtering for at least 20% tissue per crop, 5,630 crops remained. A model trained on these crops with recipe B reached a tile CD3+ area ICC of 0.54 on the 151 eligible HIT test pairs (raw input), against a median of 0.38 for the human-trained models on the same tiles and 0.28 on Reinhard input. Its outputs lacked cellular detail: no virtual cell was detected on 116 of the test tiles. It is therefore a tile-level reference for the amount of DAB. It does not bound cell-level agreement and is not a functioning virtual stain for dogs. A possible reason is that the paired canine images share little cell-level structure (fine-scale hematoxylin correlation 0.08, against 0.73 for the human same-section pairs).

*Calibration.* On cats, the prior-corrected probabilities of the ResNet-18 nucleus classifier had a Brier score of 0.172 [0.154, 0.192], an expected calibration error of 0.130 [0.106, 0.157] and a recalibration slope of 0.938 [0.752, 1.140]. The reference is annotator consensus on H&E with a prevalence set by its construction, so these values are descriptive.

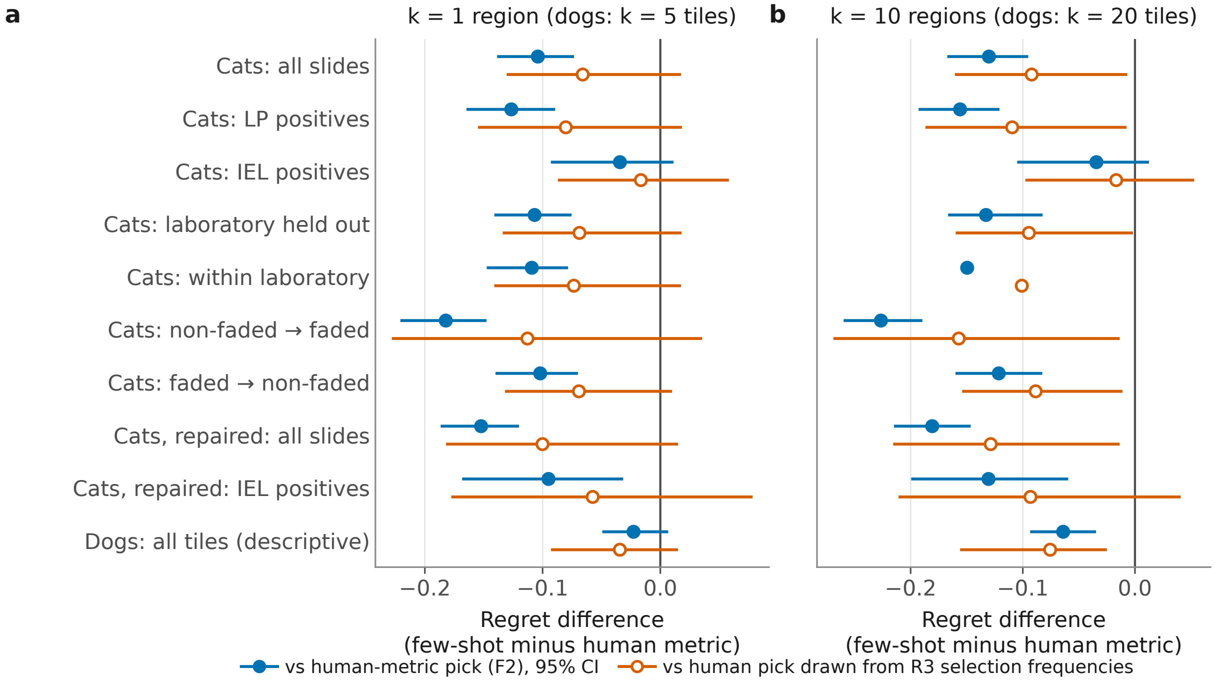



**Supplemental Figure S7:** Few-shot minus human-metric regret on identical evaluation remainders (post hoc); negative values favour few-shot selection. (a) $k = 1$ annotated region (dogs: 5 tiles); (b) $k = 10$ regions (dogs: 20 tiles). Filled: against the fixed human-selected model; open: against a human selection drawn from its selection frequencies (Section S7). Strata are defined in Section S3. Bars: 95% CIs from a unit-cluster bootstrap of the whole procedure. Dogs: descriptive. Values in Table S14.

**Supplemental Table S14:** Paired few-shot regret differences (post hoc): mean over draws of few-shot regret minus human-metric regret on the same evaluation remainder (negative favours few-shot), with $P$(few-shot better). Last column: human selection drawn from its selection frequencies. $n_{\mathrm{eval}}$: mean evaluation units per draw. 95% CIs: unit-cluster bootstrap of the whole procedure. [e] exact enumeration; ‡ CI suppressed. Joint rows: few-shot choice of model and preprocessing condition minus few-shot choice of model alone. Dogs: tiles are the units, so the intervals understate the variance.

| Design | $k$ | $n_{\mathrm{eval}}$ | Few-shot − human metric | P(few-shot better) | Few-shot − frequency-weighted |
| --- | --- | --- | --- | --- | --- |
| *Cats, centroid labels (98 slides)* | | | | | |
| All slides | 1 | 97 | −0.104 [−0.137, −0.075][e] | 0.95 [0.88, 1.00] | −0.066 [−0.129, 0.016] |
| | 3 | 95 | −0.120 [−0.156, −0.088][e] | 0.99 [0.97, 1.00] | −0.082 [−0.149, 0.002] |
| | 10 | 88 | −0.130 [−0.166, −0.096] | 1.00 [1.00, 1.00] | −0.092 [−0.159, −0.008] |
| LP positives | 1 | 84 | −0.127 [−0.163, −0.091][e] | 0.95 [0.89, 0.99] | −0.080 [−0.154, 0.017] |
| | 3 | 82 | −0.144 [−0.181, −0.106][e] | 0.99 [0.96, 1.00] | −0.097 [−0.172, 0.000] |
| | 10 | 75 | −0.156 [−0.192, −0.122] | 1.00 [1.00, 1.00] | −0.109 [−0.185, −0.009] |
| IEL positives | 1 | 27 | −0.034 [−0.092, 0.010][e] | 0.82 [0.38, 1.00] | −0.016 [−0.086, 0.057] |
| | 3 | 25 | −0.036 [−0.093, 0.010][e] | 0.87 [0.38, 0.99] | −0.018 [−0.090, 0.050] |
| | 10 | 18 | −0.034 [−0.104, 0.011] | 0.93 [0.39, 0.96] | −0.017 [−0.096, 0.051] |
| Laboratory held out | 1 | 89 | −0.107 [−0.140, −0.077][e] | 0.93 [0.85, 0.99] | −0.069 [−0.133, 0.017] |
| | 3 | 86 | −0.122 [−0.155, −0.092][e] | 0.99 [0.96, 1.00] | −0.084 [−0.147, 0.000] |
| | 10 | 84 | −0.133 [−0.165, −0.084][e] | 1.00 [1.00, 1.00] | −0.095 [−0.159, −0.003] |
| Within laboratory | 1 | 12 | −0.109 [−0.146, −0.080][e] | 0.96 [0.81, 1.00] | −0.073 [−0.140, 0.016] |
| | 3 | 11 | −0.125 [−0.164, −0.095][e] | 0.98 [0.84, 1.00] | −0.085 [−0.158, 0.003] |
| | 10 | 6 | −0.150[‡,e] | 0.99 | −0.101 |
| Non-faded to faded | 1 | 22 | −0.182 [−0.220, −0.149][e] | 0.89 [0.85, 1.00] | −0.113 [−0.227, 0.034] |
| | 3 | 22 | −0.210 [−0.246, −0.174][e] | 0.99 [0.96, 1.00] | −0.141 [−0.250, 0.002] |
| | 10 | 22 | −0.226 [−0.258, −0.191] | 1.00 [1.00, 1.00] | −0.157 [−0.268, −0.015] |
| Faded to non-faded | 1 | 76 | −0.102 [−0.139, −0.071][e] | 1.00 [1.00, 1.00] | −0.069 [−0.131, 0.009] |
| | 3 | 76 | −0.112 [−0.150, −0.076][e] | 1.00 [1.00, 1.00] | −0.079 [−0.143, −0.003] |
| | 10 | 76 | −0.121 [−0.159, −0.084] | 1.00 [1.00, 1.00] | −0.089 [−0.153, −0.012] |
| *Cats, repaired labels (post hoc)* | | | | | |
| All slides | 1 | 97 | −0.152 [−0.185, −0.121][e] | 0.98 [0.94, 1.00] | −0.100 [−0.181, 0.014] |
| | 3 | 95 | −0.172 [−0.208, −0.141][e] | 1.00 [0.99, 1.00] | −0.120 [−0.206, −0.003] |
| | 10 | 88 | −0.181 [−0.214, −0.148] | 1.00 [1.00, 1.00] | −0.129 [−0.214, −0.015] |
| IEL positives | 1 | 29 | −0.095 [−0.167, −0.033][e] | 0.87 [0.65, 1.00] | −0.057 [−0.176, 0.077] |
| | 3 | 27 | −0.119 [−0.195, −0.055][e] | 0.97 [0.87, 1.00] | −0.081 [−0.197, 0.043] |
| | 10 | 20 | −0.131 [−0.198, −0.061] | 1.00 [0.88, 1.00] | −0.093 [−0.209, 0.039] |
| *Dogs, area ICC (1,746 tiles; descriptive)* | | | | | |
| All tiles | 5 | 1741 | −0.023 [−0.048, 0.005] | 0.71 [0.39, 0.77] | −0.034 [−0.092, 0.014] |
| | 20 | 1726 | −0.064 [−0.092, −0.036] | 0.80 [0.59, 0.93] | −0.076 [−0.155, −0.026] |
| *Choosing the input arm as well (joint model × arm few-shot minus prespecified-arm few-shot)* | | | | | |
| Cats, centroid labels | 1 | | 0.008 [−0.003, 0.019] | 0.43 [0.30, 0.54] | |
| | 10 | | −0.002 [−0.008, 0.005] | 0.58 [0.31, 0.76] | |
| Dogs (descriptive) | 5 | | −0.098 [−0.123, −0.076] | 0.71 [0.62, 0.77] | |
| | 20 | | −0.159 [−0.185, −0.133] | 0.91 [0.87, 0.95] | |

**Supplemental Table S15:** Label-free proxies (prespecified): Kendall $\tau_b$ of each proxy with each target metric across the 20 models (95% two-level bootstrap CIs), and the regret of choosing the model the proxy ranks best. The human source metric (97.5% CI) and random choice are shown for reference. The KID analogue uses DINOv2 features and has a different scale from Inception-based KID.

| | Feline AUROC | | Canine area ICC | |
|---|---|---|---|---|
| Label-free proxy | $\tau_b$ [95% CI] | Regret | $\tau_b$ [95% CI] | Regret |
| Ensemble agreement (vs other models, leave-one-out) | 0.74 [0.51, 0.91] | 0.006 | 0.62 [0.30, 0.83] | 0.147 |
| Stain yield (virtual DAB+ fraction) | −0.44 [−0.66, −0.13] | 0.096 | 0.60 [0.33, 0.81] | 0.199 |
| KID to real human CD3 (DINOv2) | −0.22 [−0.57, 0.11] | 0.096 | −0.18 [−0.55, 0.31] | 0.000 |
| Human source metric (97.5% CI) | −0.51 [−0.81, 0.03] | 0.142 | 0.51 [0.16, 0.77] | 0.125 |
| Random choice (expected regret) | – | 0.058 | – | 0.195 |

#### S16 Ki-67 replication

The replication was run before the analysis plan was written, and the plan fixed the metrics that are reported for it (Section S5). The means in this paragraph and in Results of the main text are means of the slide indices; Table S19 gives means over tiles, which differ slightly because slides contribute unequal numbers of tiles (released weights: 19.1% real and 8.7% virtual over tiles). With the released weights (999 tiles from 56 slides) the mean of the slide indices was 19.2% real against 8.6% virtual. After retraining with 12 slides held out it was 18.5% [10.3, 26.7] against 13.8% [9.6, 18.0]. Nuclei were detected separately on the real and the virtual image, so numerators and denominators both differ (virtual minus real nucleus count: −8.4% and 4.0%). For the held-out slides the prespecified interval is the leave-one-slide-out jackknife-$t$ interval (slope [−0.31, 0.47]). The H&E-only ridge comparator in its prespecified design, out of fold by slide over all 56 slides, gave a tile ICC of 0.11 [0.02, 0.19] and a slide ICC of 0.12 [0.00, 0.22]. The ridge columns of Table S19 use fits matched to each ASP evaluation; no ridge-minus-virtual interval excluded 0 (held-out tile ICC difference 0.11 [−0.38, 0.60]).

#### S17 Fold models, fold-specific threshold and combined predictor

These three analyses are post hoc and descriptive, with no multiplicity adjustment.

**Fold models on the targets.** Each generator's human metric comes from its 4 cross-validation fold models, whereas only the final model, trained on all slides, was applied to the targets. All fold models were therefore also scored on the feline regions and the canine tiles with the final models' inputs, readouts and labels. On cats, the median SD of a model's AUROC over its fold models was 0.028, against a between-model SD of 0.050 among the final models, and the rankings of the final models and of the fold-model means agreed with $\tau_b$ 0.463 [0.151, 0.735]. When each fold model's feline AUROC was related to its own held-out human area ICC, $\tau_b$ averaged −0.479 [−0.655, −0.244] over the folds, against −0.505 [−0.803, −0.140] for the prespecified pairing. Refitting thus changed individual feline ranks, and the negative point estimate between the source metric and the feline target persisted. On dogs (descriptive) the median fold SD was 0.057 against a between-model SD of 0.102, the rankings agreed with $\tau_b$ 0.705 [0.452, 0.878], and the fold-matched $\tau_b$ averaged 0.403 [0.151, 0.581] against 0.505 [0.307, 0.703]. The four fold models of ASP ranked 8, 8, 4 and 7 of 20 on cats within their folds, and its final model 16: the models behind the human estimate of ASP ranked higher on cats than the model that was applied. Intervals are 95% percentile intervals of a bootstrap over models with the target values fixed.

**Supplemental Table S16:** Model-generated virtual CD3 stains against comparators trained on per-nucleus labels (real CD3 status) from the same human nuclei; the comparators were evaluated out of fold by slide on the human slides, and their final fits on all human nuclei were applied to cats and dogs. Cells: AUROC [95% CI] (human, cat) or tile Spearman of predicted against real CD3+ area fraction (dog; rank only, as prespecified). $\Delta$: median of per-slide AUROC differences, virtual model minus comparator [95% CI] (human: order-statistic CI over 12 slides; cat: slide bootstrap). The cat contrast against the ResNet-18 classifier is the prespecified primary comparison, for the chosen and for the population-median model. Chosen = model with the best human area ICC (F2); median = population-median model on the cat target (C1). The foundation-model probe is scored on dogs for the Reinhard arm only.

| Scorer | Primary input | Raw input | $\Delta$ chosen − scorer | $\Delta$ median − scorer |
| --- | --- | --- | --- | --- |
| *Human, 12 held-out slides (cell-level AUROC)* | | | | |
| virtual, chosen (F2) | 0.763 | – | – | – |
| virtual, median (C1) | 0.729 | – | – | – |
| Hematoxylin disc intensity | 0.608 [0.580–0.635] | – | 0.146 [0.123–0.188] | 0.123 [0.076–0.132] |
| Hand-crafted features + logistic regression | 0.755 [0.725–0.784] | – | 0.008 [−0.038–0.034] | −0.028 [−0.062–−0.008] |
| ResNet-18, 3-seed mean (primary comparator) | 0.838 [0.813–0.861] | – | −0.071 [−0.109–−0.054] | −0.115 [−0.132–−0.101] |
| ResNet-18 + stain augmentation, 3-seed mean | 0.838 [0.816–0.857] | – | −0.072 [−0.114–−0.058] | −0.121 [−0.133–−0.091] |
| Linear probe on Midnight embeddings | 0.651 [0.628–0.673] | – | 0.116 [0.079–0.137] | 0.078 [0.042–0.102] |
| *Cat, 98 eligible slides (within-slide AUROC; primary input Reinhard 0.88)* | | | | |
| virtual, chosen (F2) | 0.649 [0.616–0.681] | 0.665 | – | – |
| virtual, median (C1) | 0.756 [0.708–0.798] | 0.671 | – | – |
| Hematoxylin disc intensity | 0.683 [0.648–0.719] | 0.697 | −0.069 [−0.119–−0.005] | 0.056 [0.013–0.076] |
| Hand-crafted features + logistic regression | 0.835 [0.806–0.864] | 0.832 | −0.191 [−0.236–−0.157] | −0.054 [−0.080–−0.026] |
| ResNet-18, 3-seed mean (primary comparator) | 0.849 [0.802–0.885] | 0.835 | −0.214 [−0.253–−0.194] | −0.074 [−0.106–−0.049] |
| ResNet-18 + stain augmentation, 3-seed mean | 0.833 [0.786–0.875] | 0.832 | −0.194 [−0.242–−0.171] | −0.059 [−0.087–−0.041] |
| Linear probe on Midnight embeddings | 0.554 [0.529–0.578] | 0.553 | 0.107 [0.052–0.145] | 0.232 [0.200–0.268] |
| *Dog, 1,746 tiles (tile Spearman; primary input Reinhard 0.88)* | | | | |
| virtual, chosen (F2) | 0.413 | 0.459 | – | – |
| virtual, median (C1) | 0.419 | 0.427 | – | – |
| Hematoxylin-positive area (no model) | 0.492 | 0.450 | – | – |
| Hematoxylin disc intensity | 0.208 | 0.394 | n/a | n/a |
| Hand-crafted features + logistic regression | −0.071 | 0.382 | n/a | n/a |
| ResNet-18, 3-seed mean (primary comparator) | −0.122 | 0.470 | n/a | n/a |
| ResNet-18 + stain augmentation, 3-seed mean | 0.372 | 0.281 | n/a | n/a |
| Linear probe on Midnight embeddings | 0.381 | – | n/a | n/a |

**Supplemental Table S17:** Thresholded per-nucleus metrics (post hoc). Generators: virtual DAB disc mean above the DAB threshold. Classifiers: score above a threshold matched to the human positive fraction on out-of-fold human scores. Rows sit at different operating points (Called +), so discrimination should be compared with average precision (AP). Cats: consensus against unmarked nuclei, 98 slides, 95% slide-bootstrap CIs. Humans: real CD3 on the same section, 12 slides, jackknife-$t$ CIs. desc.: descriptive (best model chosen on the cats themselves). * human-selected model.

| Scorer | Role | Called + (%) | Sensitivity | Specificity | Precision | AP |
|---|---|---|---|---|---|---|
| *Cats: centroid labels, Reinhard 0.88, 98 slides (pooled nuclei)* | | | | | | |
| F2* | area-ICC-selected | 5.1 | 0.09 [0.06, 0.12] | 0.97 [0.95, 0.99] | 0.60 [0.50, 0.73] | 0.49 [0.45, 0.54] |
| F3 | best human cell AUROC | 5.5 | 0.10 [0.07, 0.13] | 0.97 [0.95, 0.98] | 0.63 [0.55, 0.74] | 0.51 [0.47, 0.55] |
| C1 | median model | 2.1 | 0.03 [0.01, 0.05] | 0.98 [0.96, 1.00] | 0.43 [0.34, 0.66] | 0.55 [0.51, 0.60] |
| A2 | feline oracle (desc.) | 2.1 | 0.03 [0.02, 0.05] | 0.98 [0.97, 0.99] | 0.49 [0.38, 0.66] | 0.60 [0.56, 0.66] |
| G1 | ASP | 24.7 | 0.43 [0.38, 0.48] | 0.85 [0.82, 0.88] | 0.61 [0.57, 0.66] | 0.56 [0.52, 0.60] |
| H1 | PSPStain | 21.2 | 0.37 [0.32, 0.42] | 0.87 [0.84, 0.90] | 0.61 [0.56, 0.66] | 0.57 [0.53, 0.62] |
| Hematoxylin intensity | hematoxylin | 7.3 | 0.14 [0.10, 0.19] | 0.97 [0.95, 0.98] | 0.69 [0.61, 0.77] | 0.54 [0.49, 0.59] |
| Feature classifier | logistic reg. | 52.9 | 0.85 [0.79, 0.90] | 0.64 [0.59, 0.69] | 0.56 [0.53, 0.60] | 0.65 [0.61, 0.70] |
| ResNet-18 | ResNet-18 | 31.0 | 0.64 [0.58, 0.70] | 0.87 [0.84, 0.90] | 0.72 [0.68, 0.77] | 0.70 [0.64, 0.76] |
| ResNet-18 (augmented) | ResNet-18 + aug. | 16.2 | 0.32 [0.25, 0.38] | 0.92 [0.88, 0.95] | 0.68 [0.62, 0.76] | 0.64 [0.58, 0.71] |
| Foundation-model probe | Midnight probe | 15.3 | 0.21 [0.15, 0.28] | 0.88 [0.83, 0.92] | 0.48 [0.44, 0.53] | 0.44 [0.40, 0.47] |
| *Humans: real CD3 on the same section, lymphocyte-like nuclei, 12 slides (generators out-of-fold; classifiers at the fold-held-out threshold)* | | | | | | |
| F2* | area-ICC-selected | 11.4 | 0.36 [0.32, 0.41] | 0.93 [0.91, 0.95] | 0.51 [0.42, 0.61] | 0.42 [0.35, 0.49] |
| F3 | best human cell AUROC | 11.5 | 0.37 [0.32, 0.42] | 0.93 [0.91, 0.95] | 0.52 [0.43, 0.60] | 0.43 [0.36, 0.50] |
| C1 | median model | 4.9 | 0.15 [0.08, 0.27] | 0.97 [0.94, 0.98] | 0.49 [0.37, 0.60] | 0.35 [0.28, 0.43] |
| G1 | ASP | 10.3 | 0.28 [0.16, 0.44] | 0.93 [0.87, 0.96] | 0.43 [0.31, 0.56] | 0.36 [0.27, 0.45] |
| H1 | PSPStain | 20.8 | 0.36 [0.27, 0.46] | 0.82 [0.77, 0.86] | 0.28 [0.22, 0.34] | 0.26 [0.20, 0.32] |
| Hematoxylin intensity | hematoxylin | 16.2 | 0.21 [0.13, 0.31] | 0.85 [0.80, 0.89] | 0.21 [0.16, 0.27] | 0.21 [0.17, 0.26] |
| Feature classifier | logistic reg. | 16.1 | 0.38 [0.30, 0.47] | 0.88 [0.85, 0.91] | 0.38 [0.31, 0.45] | 0.35 [0.28, 0.42] |
| ResNet-18 | ResNet-18 | 16.1 | 0.51 [0.43, 0.58] | 0.91 [0.88, 0.92] | 0.51 [0.44, 0.58] | 0.50 [0.43, 0.58] |
| ResNet-18 (augmented) | ResNet-18 + aug. | 16.0 | 0.50 [0.43, 0.58] | 0.91 [0.87, 0.93] | 0.51 [0.44, 0.58] | 0.49 [0.44, 0.55] |
| Foundation-model probe | Midnight probe | 16.1 | 0.32 [0.23, 0.44] | 0.87 [0.82, 0.91] | 0.32 [0.28, 0.37] | 0.30 [0.24, 0.38] |

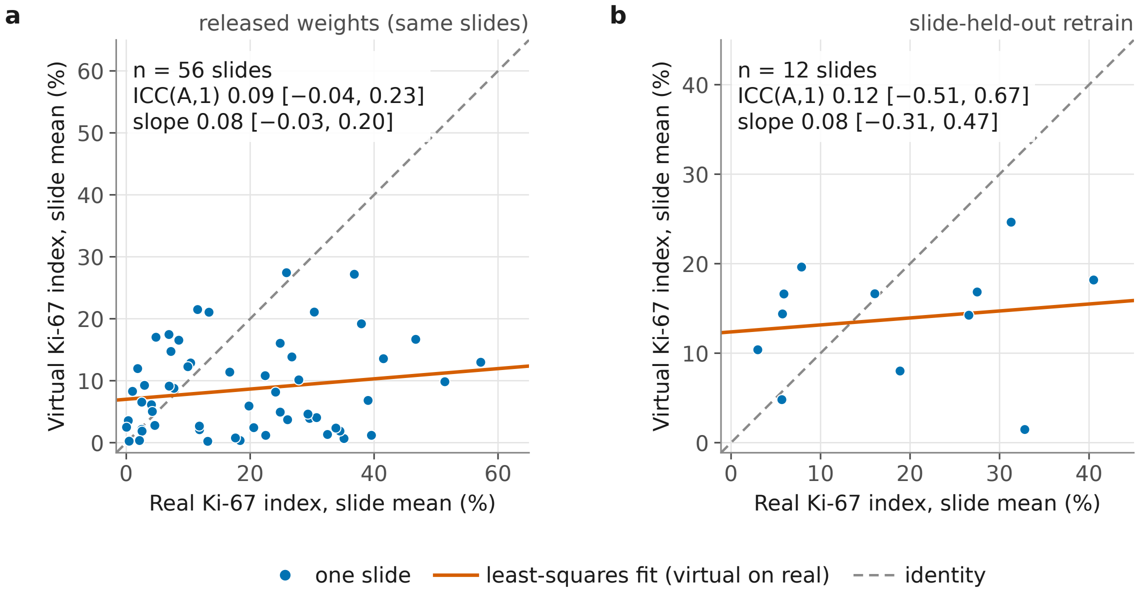


**Supplemental Figure S8:** Virtual Ki-67 (ASP on MIST) against real Ki-67: slide means of the percentage of Ki-67-positive nuclei among all detected nuclei (replication run before the analysis plan was written; reported metrics prespecified). (a) Released weights on slides that also contributed training tiles ($n = 56$; optimistic): ICC(A,1) 0.09 [−0.04, 0.23], slope 0.08 [−0.03, 0.20] (slide bootstrap). (b) Retrained with 12 slides held out: ICC(A,1) 0.12 [−0.51, 0.67], slope 0.08 [−0.31, 0.47] (jackknife-$t$).

**Supplemental Table S18:** Intraepithelial (IEL) compartment on cats (post hoc; Reinhard input): IEL positives against all unmarked nuclei of the slide, so this partly measures IEL-versus-lamina-propria discrimination. Eligible slides: 28 (centroid reference) and 30 (repaired reference). AUROC: pair-weighted within-slide, with 95% slide-bootstrap CIs. “− hematoxylin”: median per-slide AUROC difference from hematoxylin intensity. * human-selected model; † pilot model.

| | Centroid labels (prespecified) | | Repaired labels (post hoc) | |
| --- | --- | --- | --- | --- |
| Scorer | IEL AUROC | − hematoxylin | IEL AUROC | − hematoxylin |
| *Selection population: recipes A–F* | | | | |
| A1 | 0.57 [0.45, 0.70] | −0.04 [−0.14, 0.05] | 0.78 [0.71, 0.84] | 0.02 [−0.06, 0.08] |
| A2 | 0.58 [0.47, 0.69] | −0.09 [−0.15, 0.02] | 0.78 [0.72, 0.83] | −0.02 [−0.07, 0.04] |
| A3 | 0.57 [0.46, 0.68] | −0.09 [−0.17, −0.02] | 0.77 [0.71, 0.82] | −0.03 [−0.11, 0.08] |
| B1 | 0.56 [0.46, 0.67] | −0.07 [−0.15, 0.00] | 0.75 [0.69, 0.80] | −0.03 [−0.11, 0.02] |
| B2 | 0.52 [0.42, 0.63] | −0.12 [−0.19, −0.05] | 0.71 [0.65, 0.77] | −0.07 [−0.12, 0.03] |
| B3 | 0.58 [0.47, 0.69] | −0.13 [−0.16, 0.00] | 0.76 [0.71, 0.82] | −0.05 [−0.10, 0.04] |
| C1 | 0.55 [0.44, 0.66] | −0.10 [−0.20, −0.01] | 0.73 [0.66, 0.78] | −0.05 [−0.13, 0.04] |
| C2 | 0.55 [0.46, 0.65] | −0.10 [−0.19, −0.04] | 0.73 [0.68, 0.78] | −0.01 [−0.14, 0.03] |
| C3 | 0.49 [0.41, 0.57] | −0.19 [−0.23, −0.12] | 0.62 [0.57, 0.68] | −0.17 [−0.21, −0.12] |
| D1 | 0.58 [0.48, 0.69] | −0.05 [−0.15, 0.03] | 0.76 [0.71, 0.82] | −0.02 [−0.07, 0.08] |
| D2 | 0.53 [0.45, 0.62] | −0.13 [−0.22, −0.01] | 0.66 [0.59, 0.72] | −0.11 [−0.22, −0.02] |
| D3 | 0.56 [0.48, 0.66] | −0.09 [−0.19, 0.00] | 0.71 [0.63, 0.79] | −0.04 [−0.14, 0.02] |
| E1 | 0.53 [0.43, 0.64] | −0.13 [−0.18, −0.06] | 0.70 [0.63, 0.77] | −0.09 [−0.15, −0.01] |
| E2 | 0.53 [0.48, 0.60] | −0.11 [−0.22, −0.06] | 0.63 [0.58, 0.68] | −0.12 [−0.23, −0.05] |
| E3 | 0.57 [0.49, 0.67] | −0.08 [−0.17, 0.01] | 0.74 [0.69, 0.80] | −0.07 [−0.11, 0.01] |
| F1 | 0.52 [0.44, 0.61] | −0.17 [−0.25, −0.09] | 0.60 [0.54, 0.66] | −0.19 [−0.31, −0.10] |
| F2* | 0.52 [0.43, 0.61] | −0.17 [−0.26, −0.09] | 0.63 [0.57, 0.68] | −0.14 [−0.26, −0.09] |
| F3 | 0.51 [0.41, 0.60] | −0.17 [−0.27, −0.14] | 0.59 [0.53, 0.65] | −0.25 [−0.31, −0.10] |
| *Selection population: ASP and PSPStain* | | | | |
| G1 | 0.58 [0.51, 0.65] | −0.10 [−0.17, −0.01] | 0.71 [0.65, 0.76] | −0.07 [−0.13, −0.01] |
| H1 | 0.58 [0.49, 0.67] | −0.09 [−0.14, −0.02] | 0.77 [0.73, 0.81] | −0.02 [−0.10, 0.03] |
| *Pilots (excluded from the populations)* | | | | |
| pilot B† | 0.52 [0.42, 0.63] | −0.13 [−0.20, −0.05] | 0.70 [0.65, 0.76] | −0.06 [−0.15, −0.01] |
| pilot E† | 0.46 [0.40, 0.53] | −0.19 [−0.30, −0.16] | 0.54 [0.50, 0.60] | −0.24 [−0.30, −0.18] |
| *Recipe means (3 seeds)* | | | | |
| Recipe A | 0.57 [0.46, 0.68] | −0.06 [−0.16, 0.01] | 0.78 [0.72, 0.83] | −0.01 [−0.09, 0.08] |
| Recipe B | 0.56 [0.45, 0.66] | −0.10 [−0.16, −0.04] | 0.74 [0.69, 0.79] | −0.07 [−0.10, 0.03] |
| Recipe C | 0.53 [0.44, 0.62] | −0.14 [−0.18, −0.05] | 0.69 [0.64, 0.75] | −0.09 [−0.15, −0.02] |
| Recipe D | 0.56 [0.47, 0.66] | −0.14 [−0.18, 0.03] | 0.71 [0.65, 0.77] | −0.07 [−0.11, 0.03] |
| Recipe E | 0.54 [0.47, 0.63] | −0.10 [−0.19, −0.05] | 0.69 [0.64, 0.74] | −0.10 [−0.17, −0.03] |
| Recipe F | 0.51 [0.43, 0.60] | −0.19 [−0.24, −0.10] | 0.61 [0.55, 0.66] | −0.17 [−0.25, −0.09] |
| *Comparators* | | | | |
| Hematoxylin intensity | 0.69 [0.63, 0.75] | | 0.80 [0.75, 0.85] | |
| Feature classifier | 0.78 [0.73, 0.84] | 0.06 [0.02, 0.14] | 0.92 [0.89, 0.94] | 0.12 [0.05, 0.14] |
| ResNet-18 | 0.77 [0.64, 0.88] | 0.10 [0.05, 0.21] | 0.91 [0.86, 0.94] | 0.11 [0.07, 0.16] |
| ResNet-18 (augmented) | 0.70 [0.58, 0.81] | 0.05 [−0.03, 0.11] | 0.87 [0.82, 0.92] | 0.08 [0.03, 0.13] |
| Foundation-model probe | 0.46 [0.41, 0.52] | −0.18 [−0.33, −0.15] | 0.49 [0.44, 0.54] | −0.32 [−0.42, −0.19] |

**Supplemental Table S19:** Ki-67 replication on MIST (breast cancer, adjacent sections; run before the analysis plan was written, reported metrics prespecified). Mean indices are means over tiles. Released ASP weights on MIST's tile-level split (the same slides contribute training tiles: optimistic) and ASP retrained with 12 slides held out, beside an H&E-only ridge comparator fitted on matched splits. Index: percentage of detected nuclei that are Ki-67-positive. Slide bias is the mean paired difference (predicted minus measured, in percentage points). Intervals: 95% slide-bootstrap percentile intervals; for the held-out slides the prespecified interval is the jackknife-$t$ interval (for example slide ICC [−0.51, 0.67]). Image metrics from the ASP evaluation code.

| | Virtual Ki-67 (ASP) | | H&E ridge comparator | |
|---|---|---|---|---|
| Metric | Released weights (tile split) | Slide-held-out retrain | Released split | Slide-held-out |
| Tile index ICC(A,1) | 0.10 [−0.01, 0.21] | 0.10 [−0.15, 0.32] | 0.20 [0.08, 0.31] | 0.21 [−0.05, 0.44] |
| Tile Pearson $r$ | 0.14 [−0.01, 0.29] | 0.12 [−0.19, 0.36] | 0.31 [0.12, 0.48] | 0.29 [−0.09, 0.56] |
| Tile Spearman $\rho$ | 0.20 [0.01, 0.38] | 0.13 [−0.17, 0.39] | 0.34 [0.15, 0.51] | 0.31 [−0.07, 0.61] |
| Slide index ICC(A,1) | 0.09 [−0.04, 0.23] | 0.12 [−0.41, 0.56] | 0.25 [0.08, 0.38] | 0.24 [−0.17, 0.63] |
| Slide OLS slope (virtual on real) | 0.08 [−0.03, 0.20] | 0.08 [−0.29, 0.37] | 0.14 [0.05, 0.22] | 0.14 [−0.10, 0.48] |
| Mean slide bias (pp) | −10.7 [−14.6, −6.7] | −4.7 [−12.3, 2.5] | −0.2 [−3.6, 3.4] | −2.3 [−9.5, 4.1] |
| Mean real index over tiles (%) | 19.1 [15.1, 23.3] | 18.9 [11.7, 26.1] | 19.1 [15.1, 23.3] | 18.9 [11.7, 26.1] |
| Mean predicted index over tiles (%) | 8.7 [6.9, 10.8] | 14.1 [10.5, 17.3] | 19.0 [17.7, 20.3] | 16.2 [12.8, 19.2] |
| SSIM (tile mean) | 0.238 [0.222, 0.255] | 0.237 [0.206, 0.268] | – | – |
| PSNR, dB (tile mean) | 14.8 [14.4, 15.1] | 14.5 [13.8, 15.2] | – | – |
| FID | 50.8 | 42.7 | – | – |
| KID $\times 10^3$ | 19.0 | 8.1 | – | – |
| Tiles / WSIs | 999 / 56 | 1,160 / 12 | 999 / 56 | 1,160 / 12 |

**Fold-specific DAB threshold.** The prespecified DAB threshold was fitted on all 642 real human CD3 tiles, including those of each fold's held-out slides. Refitting it on each fold's training slides gave thresholds of 0.0661 to 0.0682 OD (0.9885 to 1.0194 times the global 0.0669). Each model's pooled human area ICC rose by 0.0001 to 0.0015, the source ranking of the 20 models was unchanged ($\tau_b$ between the two versions of the metric 1.000), the same model was selected, and the primary analysis gave the same $\tau_b$ on both targets (cats −0.505, 97.5% CI [−0.810, 0.034]; dogs 0.505, [0.162, 0.769]).

**Combined predictor.** To ask whether virtual DAB adds discrimination to the classifier, a logistic model $\operatorname{logit} P(\mathrm{CD3+}) = b_0 + b_1 \operatorname{logit}(p_{\mathrm{clf}}) + b_2\, d_{\mathrm{virt}}$ was fitted for each generator on the human nuclei with out-of-fold scores, where $p_{\mathrm{clf}}$ is the probability from the ResNet-18 nucleus classifier and $d_{\mathrm{virt}}$ the generator's virtual-DAB disc mean, and was applied unchanged to cats. The classifier alone reached 0.849 [0.802, 0.885] on cats under the centroid reference. Adding virtual DAB changed this by −0.0033 to 0.0018 over the 20 generators (median 0.0007; human-selected model −0.0001 [−0.0055, 0.0048]). Under the repaired reference (classifier alone 0.931 [0.913, 0.946]) the changes were 0.0018 to 0.0076 (median 0.0035). On held-out human slides (classifier alone 0.838 [0.813, 0.861]) they were 0.0001 to 0.0055 (median 0.0016). Adding the evaluated virtual-DAB readout to the classifier thus changed the feline AUROC by a few thousandths at most, and whether the change was above 0 depended on the reference standard. The intervals are conditional on the fitted combiner, and the analysis concerns lymphocyte ranking only.

### S18 Full datasets, model configurations, and selection estimates

**Supplemental Table S20:** Datasets. Human same-section pairs are the only training data of the CD3 generator panel. Feline and canine tissues were used to evaluate the panel; a separate canine baseline was trained on the HIT training split. Counts analyzed are from this study. GI, gastrointestinal; LP, lamina propria; IEL, intraepithelial lymphocytes; WSI, whole-slide image.

| Dataset (role) | Species, tissue | Units analyzed | Scale (µm/px) | Pairing | Reference standard | License |
| --- | --- | --- | --- | --- | --- | --- |
| Ounissi et al., CD3 release [28;29] (source; internal test, out of fold by slide) | Human; GI biopsies from a Crohn's disease study | 12 slide IDs; 642 tile pairs of 512 px, 600 with $\geq 20\%$ tissue; 139,409 lymphocyte-like nuclei (cell-level metric) | 0.22 native; 0.88 nominal in release | Same section (residual shift median 0.31 µm) | Real CD3 IHC on the same section | CC BY 4.0 |
| S-BIAD1129 test set, Wulcan et al. [14;30] (external target, zero-shot) | Cat; small-intestinal biopsies | 105 slides with a validation region; 104 readable (77 lymphoma, 26 enteritis, 1 normal using source diagnoses). Of these, 98 were eligible (85 LP, 28 IEL). Across 104 slides: 1,331 consensus lymphocytes, 2,646 unmarked nuclei | 0.1729 native; analyzed at 0.88 | No matched CD3 images in the release | Lymphocyte marks in one annotated region per slide: consensus $\geq 6$ of 11 core annotators, inferred to be the 11 pathologists (19,929 marks by 13 annotators); lymphocyte identity, not CD3 status | CC BY 4.0 |
| HIT CD3, Zhang et al. [16] (external target, zero-shot) | Dog; lymphoma tissue | 1,807 pairs; 1,746 with $\geq 20\%$ tissue (1,595 train, 151 test split; no dog identifiers) | 0.4916 estimated (plausible 0.40–0.53) | Adjacent sections; rigid registration in this study (shift median 3.75 µm over all 1,807 pairs) | Real CD3 IHC on the paired image | CC BY 4.0 (dataset card); noncommercial (dataset terms) |
| MIST Ki-67, Li et al. [6] (second task, published method) | Human; breast cancer | Released weights: 999 of 1,000 validation pairs analyzed, from 56 WSIs also represented in training; retrain on 3,414 tiles of 44 WSIs, tested on 1,160 tiles of 12 held-out WSIs | 0.4661 | Adjacent sections | Real Ki-67 IHC on an adjacent section | No separate data terms identified in repository |

**Supplemental Table S21:** Generators evaluated. Every model translates H&E to CD3 and was trained only on the human same-section pairs. Recipes A–F were each trained three times with different random seeds (runs are numbered, for example A1 to A3); ASP (G1) and PSPStain (H1) were trained once, giving 20 generators. Two pilot models of recipes B and E (italics) were trained before the analysis plan was fixed and are excluded from the primary analyses. Training details are in Table S1. [a]100 epochs at constant and 100 at decaying learning rate, batch 4, 256 px crops. [b]288 epochs on the 642 human training tiles for the final model. [c]Reduced budget (384 px crops), limited by computing time.

| ID | What differs | Seeds | Budget per run | Candidate panel |
| --- | --- | --- | --- | --- |
| A | U-Net, L1 loss only (no discriminator) | 3 | 200 epochs[a] | yes |
| B | pix2pix: U-Net + PatchGAN (LSGAN) + L1 | 3 | 200 epochs[a] | yes |
| C | B + stain jitter | 3 | 200 epochs[a] | yes |
| D | B + zoom augmentation | 3 | 200 epochs[a] | yes |
| E | B + stain jitter + zoom | 3 | 200 epochs[a] | yes |
| F | B with a ResNet-9 generator | 3 | 200 epochs[a] | yes |
| G | ASP, MIST launcher hyperparameters | 1 | 184,896 iterations[b] | yes |
| H | PSPStain, authors’ defaults | 1 | 38,400 iterations[c] | yes |
| *pilot B, pilot E* | *pilot checkpoints of recipes B and E, trained before the analysis plan was fixed* | *1 each* | *200 epochs*[a] | *no (sensitivity only)* |

**Supplemental Table S22:** Selection by the human validation metric in the panel of 20 generators (Table 2 of the main text), on color-matched target input. Human metric: cross-validated tile-level CD3+ area ICC over 12 slides. Feline metric: within-slide AUROC for pathologist-marked lymphocytes against unmarked nuclei (98 slides). Canine metric: tile-level CD3+ area ICC against paired CD3 (1,746 tiles). Regret is the target metric of the best model minus that of the chosen model. Primary intervals are two-level percentile bootstrap intervals (models, then slides or tiles); hierarchical intervals resample the configurations and then the training runs within each. Canine intervals resample tiles, because the dataset has no animal identifiers, and are descriptive.

| Estimate | Status | Cats<br>98 slides, lymphocyte AUROC | Dogs<br>1,746 tiles, area ICC (descriptive) |
| --- | --- | --- | --- |
| Kendall $\tau_b$, 20 generators [97.5% CI] | primary | −0.51 [−0.81, 0.03] | 0.51 [0.16, 0.77] |
| hierarchical 95% CI (configurations, then seeds) | post hoc | [−0.79, 0.19] | [0.01, 0.83] |
| Configuration-level $\tau_b$, 8 configuration means (exact $p$) | post hoc | −0.36 ($p = 0.28$) | 0.50 ($p = 0.11$) |
| $\tau_b$, the 18 pix2pix-family models A–F [97.5% CI] | prespecified sensitivity | −0.66 [−0.86, −0.10] | 0.56 [0.09, 0.82] |
| $\tau_b$, raw (unnormalized) target input [97.5% CI] | prespecified sensitivity | −0.09 [−0.47, 0.38] | 0.16 [−0.25, 0.51] |
| Human-selected model / best model on the target | primary | F2 / A2 | F2 / E2 |
| Rank of the human-selected model on the target (1 = best) | post hoc | 19 of 20 | 6 of 20 |
| Regret of the human-selected model [95% CI] | primary | 0.142 [0.018, 0.171] | 0.125 [0.000, 0.199] |
| Expected regret of a random choice [95% CI] | primary | 0.058 [0.035, 0.082] | 0.195 [0.097, 0.232] |
| Regret difference, human-selected minus random [95% CI] | primary | 0.084 [−0.041, 0.113] | −0.071 [−0.123, 0.026] |
| hierarchical 95% CI | post hoc | [−0.048, 0.107] | [−0.196, 0.045] |
| $\tau_b$ between the cat and dog target metrics [95% CI] | prespecified secondary | −0.41 [−0.69, −0.14] | |
